# Enzyme Pre-organization Enables In Vivo Redox Cycle Using Synthetic Cofactors

**DOI:** 10.64898/2026.12.23.776536

**Authors:** Yu Ping, Minh-Anh L. Dinh, Karissa C. Kenney, Emma Luu, Jerzy Osipiuk, Parth R. Bandivadekar, Hans Jefferson C. Ng, William B. Black, Tyler P. LaFortune, Changsoo Chang, Michael Endres, Julia Butelet, Tiger M. Wilson, Shem S. Manchala, Chloe Chuayiuso, Katrina Bittar, Karolina Michalska, Yasuo Yoshikuni, Justin B. Siegel, Gregory A. Weiss, Surl-Hee Ahn, Andrzej Joachimiak, Han Li

## Abstract

Simple synthetic noncanonical redox cofactors (NRCs) are analogs of nicotinamide adenine dinucleotide (phosphate), NAD(P), that have the potential to support scalable biocatalysis. Their modular chemical scaffolds enable tuning of reduction potentials, envisioned to match each enzyme reaction to its thermodynamic requirements. However, their utility has remained largely confined to in vitro reactions. Here, we demonstrate simple synthetic NRC-mediated electron cycling in vivo, enabled by phosphite dehydrogenase (PTDH) variants, which emerged from directed evolution, paired with novel NRCs such as 1-(3-(4-methoxyphenyl))propylnicotinamide (P3NA-OMe^+^), identified from combinatorial enzyme-cofactor screening. Because the PTDH variants have largely diminished NAD(P)^+^-dependent activity, the electrons they garner can establish a synthetic NRC-based reducing power in *Escherichia coli* cells to increase biocatalysis specificity while simultaneously curtailing the electron supply to NAD(P)H-dependent side reactions. X-ray crystallography and molecular dynamics simulations reveal that the mutations remodel the enzyme’s global conformational ensemble, such that the active site becomes pre-organized without induction by nucleotide cofactor binding. This mechanism provides a potential blueprint for engineering other simple synthetic NRC-dependent enzymes and for rationally programming cellular redox networks.

## Introduction

Noncanonical redox cofactors (NRCs) are analogs of the universal, natural redox cofactors nicotinamide adenine dinucleotide (phosphate) (NAD(P)^+^). Development of NRCs as NAD(P)^+^ alternatives in biomanufacturing is mainly driven by two separate goals: (1) Simple synthetic NRCs such as 1-benzylnicotinamide (BNA^+^) (Fig. 1A) have been explored to support in vitro enzymatic conversion^1–9^ because they cost 10 to 100-fold less than NAD(P)^+^ ^10,11^, and can be customized to alter their redox potential^12^ or include new functional groups which may support improved protein engineering capabilities. (2) Nucleotide-based NRCs such as nicotinamide mononucleotide (NMN^+^) (Fig. 1A) and nicotinamide cytosine dinucleotide (NCD^+^) have been targeted for in vivo applications to specifically direct electron flow in the cells, which holds promise to free synthetic metabolic pathways from NAD(P)/H redox balance dictated by the cell physiology, and preserve reducing power or oxidative power from being consumed by undesirable side reactions^13–18^.

**Fig. 1.**
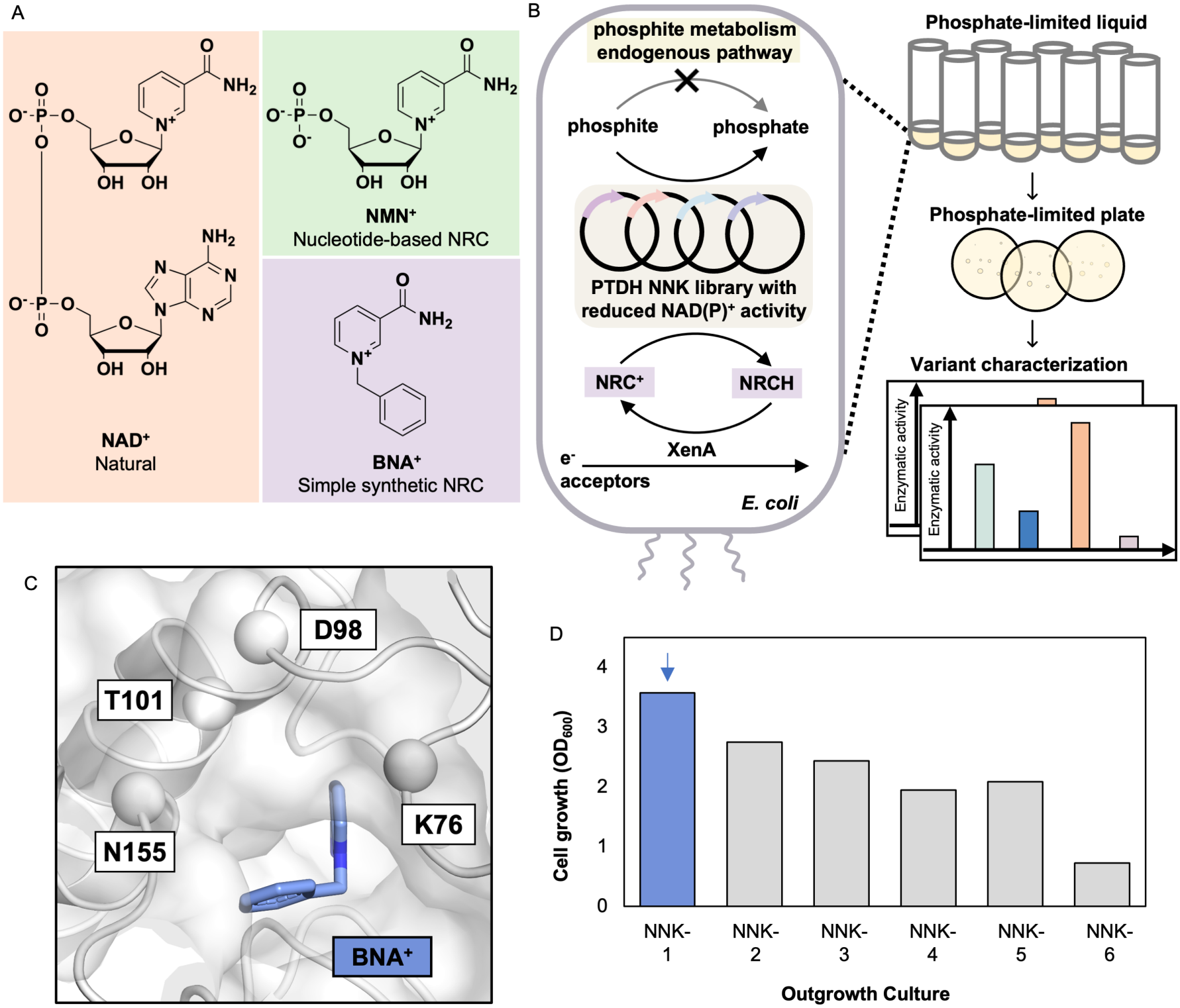
Growth selection platform evolving PTDH to utilize simple synthetic noncanonical redox cofactors (NRCs). A) Structures of representative natural cofactor, nucleotide-based NRC, and simple synthetic NRC. B) Endogenous phosphate metabolism is knocked out, so that orthogonal PTDH variants must use NRCs to produce life-essential phosphate to rescue growth. Variants that grew in phosphate-limited liquid and plate selection were purified and characterized. C) Model of NRC-01 overlaid with BNA^+^ (cyan) shows NNK library sites adjacent to the synthetic NRC. D) Cell growth of NNK library in the growth selection strain (Δ*phoA*Δ*phoB*Δ*ushA*Δ*pncC*Δ*phnI::kan* with pQF-XenA transformed) with 2 mM BNA^+^ supplemented. NNK libraries were built on PTDH variant NRC-01, which has reduced NAD(P)^+^ activity compared to its parent TS-PTDH. Culture indicated in cyan and with blue arrow was collected for spreading onto plates (NNK-1 at 144 hours). NAD^+^: nicotinamide adenine dinucleotide, NMN^+^: nicotinamide mononucleotide, BNA^+^: 1-benzylnicotinamide.

Until this work, efforts in these two directions remained largely unconverged, with the work surrounding NMN^+^ representing an exception^13,19–22^. NMN^+^ was first explored in vitro, thanks to its lower cost^10^ and faster mass transfer than NAD(P)^+^ ^22^. More recently, NMN^+^ has been established as an orthogonal redox cofactor in *E. coli*, due to its biosynthetic accessibility in vivo^23–26^, and the discovery of design principles to engineer enzymes to use NMN(H) while excluding NAD(P)/H^13,18,19,27–29^. However, NMN^+^ as a single tool has limitations: (1) NMN^+^ may be metabolized or degraded in some organisms^23^; (2) NMN^+^ only provides the same standard reduction potential as NAD(P)^+^ (*E*⁰= -320 mV)^13^, although the actual reduction potential can be modulated via controlling the ratio of NMN^+^/NMNH^19^. Both limitations stem from the fact that NMN^+^ is a nucleotide-based NRC.

If the large number of simple synthetic NRCs can be established in vivo as parallel redox cofactors to NAD(P)^+^, their highly divergent, customizable chemical structures can be tailored to match the reduction potential needs of individual metabolic reactions to achieve optimal energy transfer^30–32^. Although simple synthetic NRCs are difficult to synthesize endogenously in vivo, their extremely low cost allows their supplementation on a large scale, particularly when they are recycled. Indeed, simple synthetic NRCs may be designable for cellular intake^33,34^. Additionally, since various nucleotide-based NRCs inhibit or resist cleavage by NAD-degradation enzymes^35–38^, simple synthetic NRCs might similarly resist the myriad of nucleotide degradation enzymes in vivo.

In realizing this vision of using simple synthetic NRCs in vivo, the lack of suitable enzyme catalysts is the most significant roadblock. Previously engineered or discovered enzymes that accept simple synthetic NRCs largely retain high levels of activity with NAD(P)^+1,3,8,9,39^, which causes the enzymes to predominantly turn over the natural cofactors present in vivo. Conversely, existing enzymes engineered to exclude NAD(P)^+^ are specialized in using nucleotide-based NRCs such as NMN^+^, and only exhibit weak activity toward simpler synthetic NRCs^27,40^.

Here, we report phosphite dehydrogenase (PTDH) NRC-02-ES, the first enzyme to cycle a simple synthetic NRC in vivo. PTDH NRC-02-ES’s apparent *K*_M_ values for NAD^+^ and NADP^+^ (10.94 and 19.16 mM) are ∼4- and 160-fold greater than the intracellular cofactor concentrations (total NAD(H) and NADP(H) pools are ∼2.7 and ∼0.12 mM in *E. coli* respectively^41^), which may result in a low active site occupancy by natural redox cofactors, and thus free up enzyme turnover capacity for NRCs. We demonstrate the application of this system by using PTDH NRC-02-ES to supply reducing equivalents from an inexpensive electron source, phosphite, to a model biomanufacturing target compound, levodione. Compared to the parallel system mediated by the previously reported parent scaffold *Pseudomonas stutzeri* thermostable PTDH (“TS-PTDH” or “TS”)^42^, which predominantly cycles NAD(P)^+^, NRC-02-ES paired with a simple synthetic NRC, 1-(3-(4-methoxyphenyl))propylnicotinamide (P3NA-OMe^+^), increased levodione yield from 5% to 81% in *Escherichia coli* resting cells, because the supply of reducing equivalents to a plethora of NAD(P)H-dependent side-reactions coexisting in the cells is severely restricted. Simple synthetic NRC redox cycling has also been detected using an in vivo fluorescent assay, and enhanced *E. coli* cell growth on phosphite.

More importantly, this work sheds light on overcoming a fundamental limit in engineering simple synthetic NRC-dependent enzymes. NAD(P)^+^ binding forms a large number of contacts with the enzymes, which is well known to provide energy to drive the enzymes into catalytically active conformations^43–48^. Simple synthetic NRCs inevitably form less extensive interactions with the enzymes, generating insufficient driving force for the conformational change. Until this work, solutions to this problem have not been explicitly elucidated. Using X-ray crystallography and molecular dynamics simulations to study the mechanism of NRC-02-ES, we pinpoint that the double mutations D98E-N155S (ES) help bring two domains of PTDH together, increasing the tendency to sample the catalytically active “closed” conformation^43^. This is predicted to lower the energy demand for the enzyme to shift from “open” to “closed” states. Curiously, the mutations do so by precisely mimicking the phosphate group present in NAD^+^, which therefore compensates for the lack of phosphate group in simple synthetic NRCs. The same double mutation pair was transported onto four other PTDH scaffolds, and yielded promiscuous and highly active NRC-utilizing enzymes, including LY-13-ES reaching >1,300 total turnover number (TTN) with BNA^+^, exceeding the TTN reported in existing literature for cycling simple synthetic NRCs^5^. Given that cofactor-induced domain movement is a universal requirement for many redox enzymes to function^49–51^, the design solution we find here may be broadly applicable to engineering other NRC-dependent enzymes.

## Results

### Directed evolution of PTDH using high-throughput growth selection

PTDH converts phosphite to phosphate, with the latter being essential for *E. coli* growth. Based on this, we constructed an *E. coli* strain (Δ*phoA*Δ*phoB*Δ*ushA*Δ*pncC*Δ*phnI*::*kan*) that disrupts the endogenous pathways for metabolizing phosphite into phosphate^52–54^. As a result, this strain can only grow using phosphite as the sole phosphorus source when a functional PTDH is introduced heterologously (Fig. 1B).

Our recent efforts afforded us PTDH variants NRC-01 (TS-PTDH A155N-E175W-A176G-L208V-G154Q-K177E) and NRC-02 (TS-PTDH A155N-E175A-A176F-G154Q-K177E) with diminished NAD(P)^+^ activity^18^. In this recent work, cells with similar phosphate metabolism knockouts harbored NRC-01 and showed negligible growth in liquid MOPS minimal medium with 1.32 mM phosphite as the sole phosphorus source^18^. With NRC-01 as phosphate producer, cell growth was restored when *P. putida* XenA was co-expressed as a NRC-recycling partner (Fig. 1B) with NMN^+^ supplementation in the medium^18^. These results suggested that NRC-01 is impaired in using NAD(P)^+^ in vivo, which provides a suitably low background for selecting NRC-dependent PTDH activity.

We therefore used NRC-01 as the starting scaffold in growth selection, aiming to open activities toward other NRCs beyond NMN^+^. We targeted BNA^+^ as a model simple synthetic NRC. Guided by the modeled structure of NRC-01 overlaid with BNA^+^, residues K76, D98, T101 and N155 in the cofactor binding pocket were subjected to simultaneous site-saturation mutagenesis (Fig. 1C). The constructed NRC-01 library with introduced NNK degenerate codons was transformed into the above-mentioned selection strain, yielding ∼ 2 × 10^7^ transformants which sufficiently covered the theoretical library size by more than 10-fold (20^4^=160,000).

Screening of the library was first carried out in liquid minimal MOPS medium containing 4 g/L glucose, 0.2 mM IPTG, 1.32 mM phosphite and 2 mM BNA^+^. After rescuing library transformants in permissive condition (with phosphate), six outgrowth cultures (NNK-1 through NNK-6) in selective medium (no phosphate) were monitored over time. Negative control cultures without exogenous cofactor supplementation were also studied (Supplementary Fig. 1). Then a small portion of cell cultures showing the highest OD_600_ (NNK-1, Fig. 1D) was spread on the MOPS selective agarose plate with the same medium composition as liquid selection for a second-round screening (Fig. 1B). The largest colonies were characterized by sequencing the PTDH variants they contained. Surprisingly, the colonies obtained from independent selection revealed only one unique mutation pattern, namely D98E-N155S (ES) on top of NRC-01. T101 and K76 remained unchanged. We sought to revalidate if these mutations truly improved BNA^+^ activity, and investigated whether they also improved activity for other synthetic NRCs.

### The ES mutations impart broad NRC activity across different PTDH scaffolds

We characterized NRC-01-ES (TS-PTDH D98E-N155S-E175W-A176G-L208V-G154Q-K177E), obtained from directed evolution, with a large panel of NRCs, in comparison to its evolution parent NRC-01 (Fig. 2A, Supplementary Fig. 2). Furthermore, to test the translatability of ES mutations, we migrated them onto the original TS-PTDH and other variants that we engineered previously^18,27^ (Fig. 2A). Among them, NRC-02 (TS-PTDH A155N-E175A-A176F-G154Q-K177E) was engineered to be active with NMN^+^ while discriminating against NAD(P)^+^, and LY-7 (TS-PTDH A155N-E175W-A176G-L208V) and LY-13 (TS-PTDH A155N-E175A-A176F) were characterized to have cofactor scope broadened beyond NAD^+^ (natively preferred) to NADP^+^ and NMN^+^ ^18^ (Supplementary Table 2).

**Fig. 2.**
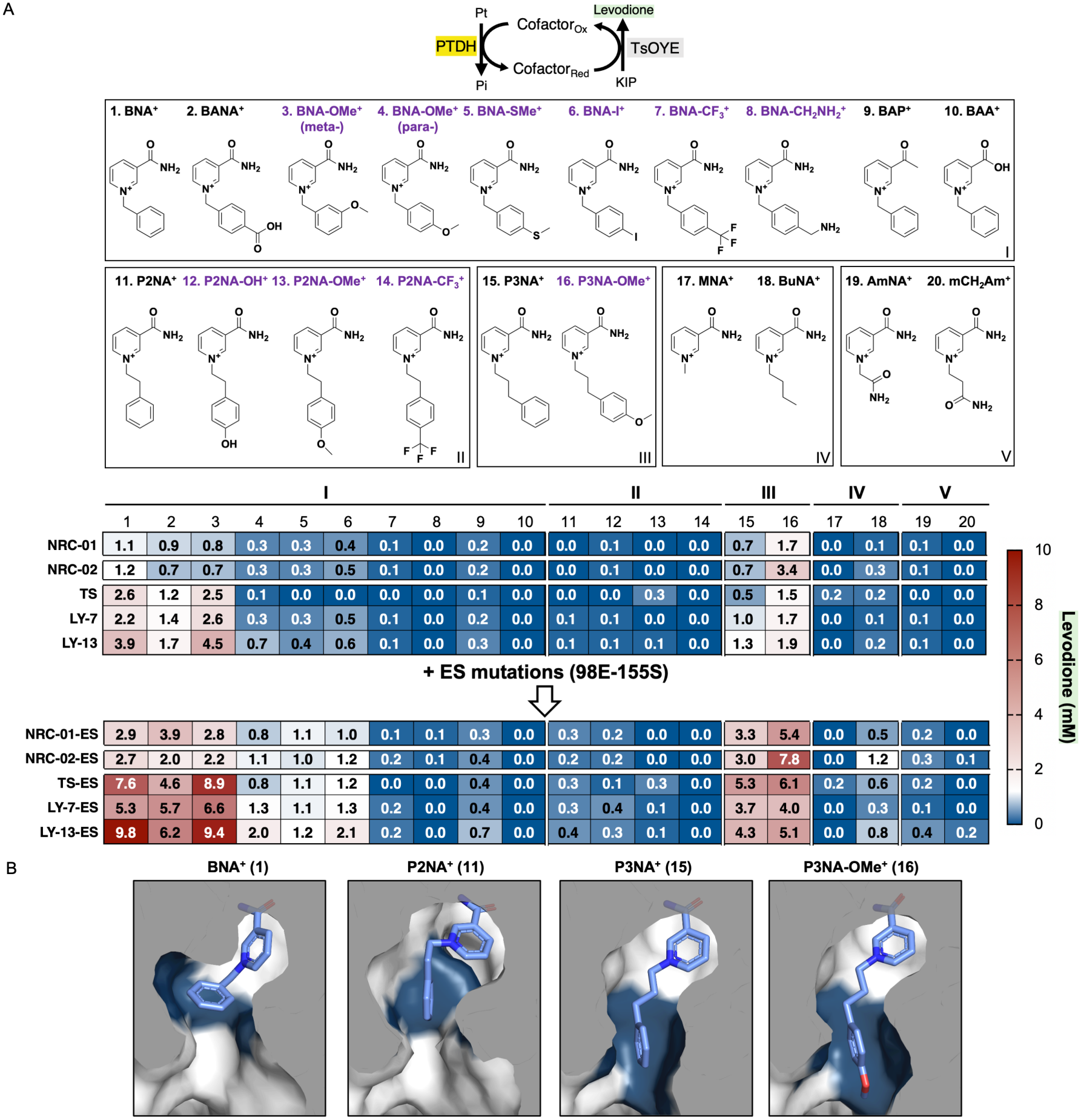
Activity and binding poses of PTDH variants with simple synthetic NRCs. A) Heatmap of levodione production with varied PTDH variants and cofactors. Reactions were carried out for 74 hours, containing 10 mM KIP, 100 mM phosphite, 10 μM *Ts*OYE, 30-50 μM PTDH, 20 mM cofactor, and 12% DMSO. Cofactors highlighted in purple are new to the field. Cofactors are divided into five classes: I, BNA^+^ and its derivatives; II, P2NA^+^ and its derivatives; III, P3NA^+^ and its derivative; IV, aliphatic cofactors; V, polar cofactors. Redder color indicates higher levodione production facilitated by higher PTDH-NRC activity; ES mutations improve activity for varied cofactors on different PTDH scaffolds. Data were generated from three technical replicates (see Supplementary Fig. 2 for individual bar chart data and statistical analysis). Activity values are rounded to the nearest tenth. B) Prediction of binding modes of NRC-02-ES with BNA^+^, P2NA^+^, P3NA^+^, and P3NA-OMe^+^. The surface of interaction is highlighted (dark blue). Results suggest a bifurcated binding pocket where the intermediate length P2NA^+^ is not well-positioned, potentially explaining its lower activity with NRC-02-ES. Pt: phosphite, Pi: phosphate, Ox: oxidized, Re: reduced, KIP: ketoisophorone, BNA^+^: 1-benzylnicotinamide bromide, BANA^+^: 1-(4-carboxy)benzylnicotinamide bromide, BNA-OMe^+^ (meta-): 1-(3-methoxy)benzylnicotinamide bromide, BNA-OMe^+^ (para-): 1-(4-methoxy)benzylnicotinamide bromide, BNA-SMe^+^: 1-(4-methylthio)benzylnicotinamide bromide, BNA-I^+^: 1-(4-iodo)benzylnicotinamide bromide, BNA-CF_3_^+^: 1-(4-trifluoromethyl)benzylnicotinamide bromide, BNA-CH_2_NH_2_^+^: 1-(4-aminomethyl)benzylnicotinamide bromide, BAP^+^: 1-benzyl-3-acetylpyridine chloride, BAA^+^: 1-benzylnicotinic acid bromide, P2NA^+^: 1-phenethylnicotinamide bromide, P2NA-OH^+^: 1-(4-hydroxy)phenethylnicotinamide bromide, P2NA-OMe^+^: 1-(4-methoxy)phenethylnicotinamide bromide, P2NA-CF_3_^+^: 1-(4-trifluoromethyl)phenethylnicotinamide bromide, P3NA^+^: 1-(3-phenyl)propylnicotinamide bromide, P3NA-OMe^+^: 1-(3-(4-methoxyphenyl))propylnicotinamide bromide, MNA^+^: 1-methylnicotinamide iodide, BuNA^+^: 1-butylnicotinamide bromide, AmNA^+^: 1-(2-carbamoylmethyl)-nicotinamide chloride, mCH_2_Am^+^: 1-(2-carbamoylethyl)-nicotinamide chloride.

We systematically designed and synthesized NRCs with the following logic: (1) We screened known and novel NRCs with varied chain length and substitutions (Fig. 2A, classes I, II, and III, novel cofactors in purple lettering) starting from BNA^+^, the most commonly used, model synthetic NRC, and (2) we screened NRCs that are devoid of benzyl tails (Fig. 2A, classes IV and V). The latter category is less explored, possibly because the cofactors provide minimal handles for enzymes to recognize. We performed a cofactor recycling assay with the ene reductase from *Thermus scotoductus* (*Ts*OYE), which catalyzed conversion of 10 mM ketoisophorone (KIP) to levodione as the readout^55^. *Ts*OYE is well established to have promiscuous activity for NRCs, including BNAH^55^. Reactions were carried out for 74 hours, containing 10 mM KIP, 100 mM phosphite, 10 μM *Ts*OYE, 30-50 μM PTDH, 20 mM cofactor, and 12% dimethyl sulfoxide (DMSO) to solubilize KIP and cofactors.

Class I cofactors saw broad positive hits of activity, in particular BNA^+^ (cofactor 1), 1-(4-carboxy)benzylnicotinamide (BANA^+^, cofactor 2), and 1-(3-methoxy)benzylnicotinamide (BNA-OMe^+^ (meta-), cofactor 3). Curiously, when substitutions were moved to the para-position (cofactors 4 to 8), activities drop off significantly, though they are still detectable. For the most positive hits, first, the variant obtained, variant NRC-01-ES, showed ∼2.6-fold higher activity with BNA^+^ compared to the parent NRC-01, confirming the improvement achieved in directed evolution. Second, the best enzyme for Class I cofactors is LY-13-ES (TS-PTDH D98E-N155S-E175A-A176F), which works with BNA^+^, BANA^+^, and BNA-OMe^+^ (meta-) (cofactor 1 to 3) to yield 9.8, 6.2, and 9.4 mM levodione respectively, corresponding to 98%, 62% or 94% conversion. Kinetic parameter characterization showed that LY-13-ES’s apparent catalytic efficiency (*k*_cat_/*K*_M_) with BNA^+^ was at least three times higher than those of the other scaffolds characterized (Supplementary Table 3), including its non-ES counterpart LY-13. A similar trend is also observed for the kinetic parameters for BNA-OMe^+^ (meta-) (Supplementary Table 3).

The excellent yields of levodione with BNA^+^ and BNA-OMe^+^ (meta-) is exciting because this enzyme-synthetic NRC pair could be applied to recycle cofactor in cell-free catalysis, which becomes especially cost-effective given synthetic NRCs’ low cost. Compared to another previously developed NRC cycling enzyme, *Saccharolobus solfataricus* glucose dehydrogenase (SsGDH) I192T/V306I (TTN: 1183)^5^, LY-13-ES exhibited a higher total turnover number of 1354 with BNA^+^ and remained active for 11 days (Supplementary Fig. 3). Although their TTN was not reported, two other systems in the literature have higher turnover rate for simple synthetic NRCs: *Thermobifida fusca* F_420_:NADPH oxidoreductase (*Tfu*-FNO) G29W, which has a turnover number of 25 min^-1^ with BNA^+^ ^2^, and *Hydrogenophilus thermoluteolus* soluble hydrogenase (*Ht*SH), which has a turnover frequency of >1.6 s^-1^ with BAP^+[1]^. However, the *Tfu*-FNO system requires an additional F_420_ or analogous cofactor, and the *Ht*SH system requires H_2_ bubbling, so PTDH LY-13-ES represents a simpler and more scalable alternative for cycling.

1-benzyl-3-acetylpyridine (BAP^+^, cofactor 9) and 1-benzylnicotinic acid (BAA^+^, cofactor 10) contain substitutions on the nicotinamide moiety of the cofactor which are known to alter the cofactor’s redox potential (leading to higher and lower reduction potentials, respectively, for BAP^+^ and BAA^+^)^32^. While BAP^+^ had activity, BAA^+^ did not, consistent with the fact that the latter has lower reduction potential and is theoretically more thermodynamically challenging to reduce.

Class II contains 1-phenethylnicotinamide (P2NA^+^) and its analogs (cofactors 11-14), while class III contains 1-(3-phenyl)propylnicotinamide (P3NA^+^) and its analog (cofactors 15-16). Compared to class I, the linker chain between phenyls is elongated. As seen with class I, ES mutations provide surprising benefits for several cofactors cycled, across different enzyme scaffolds and cofactors in classes II and III. Unexpectedly, class III cofactors overall had higher activity than class II, though the former have seemingly more pronounced hindrance due to their bigger sizes.

Rosetta modeling was used to understand the mechanism, by predicting the binding modes of NRC-02-ES with BNA^+^, P2NA^+^, P3NA^+^ and P3NA-OMe^+^ (Fig. 2B), because this variant exemplifies the pattern of disliking Class II. The results suggest a bifurcated binding pocket that can accommodate two possible binding poses: the tail of the short BNA^+^ fits in one branch of the pocket, while the longer P3NA^+^ and P3NA-OMe^+^ fit in the other branch by adopting a different binding pose. The intermediate length P2NA^+^ is not well-positioned in either branch of the binding pocket, and does not have as many surface interactions with pocket residues as the other cofactors, potentially explaining its lower activity with NRC-02-ES.

These findings suggest that not only the size but also the flexibility and geometry of cofactors are important in enzyme binding. Since the binding pocket shape is variable from enzyme to enzyme, systematically covering cofactor chemical space with a set of carefully curated probes, like the panel used here, will be both informative and experimentally tractable to guide future fine-tuning of protein/cofactor interactions.

Class IV and V cofactors do not have benzyl tails; class IV contains small nonpolar cofactors and class V contains small polar cofactors. PTDH variants are not very active with these NRCs. However, the ES mutations still help to boost activity across some scaffold-cofactor pairs. The cofactors in these classes are interesting due to their low redox potentials: NAD(P)^+^’s redox potential is -320 mV, while BNA^+^’s is -361 mV, and 1-(2-carbamoylmethyl)-nicotinamide (AmNA^+^) and 1-methylnicotinamide (MNA^+^) are lower still at -385 and -403 mV respectively^2,31^. Such cofactors may provide thermodynamic driving force for challenging reduction reactions, such as the reduction of CO_2_, which is a reaction of interest for a sustainable circular carbon economy^56^. PTDH has a strong thermodynamic driving force for oxidizing phosphite to phosphate^57^, which makes it promising for recycling low redox potential cofactors. Further engineering is needed to improve PTDH’s activity for class IV and V NRCs.

Many of these cofactors have not been reported before or are newly published by authors of this work^39,58^ (Fig. 2A, purple lettering), demonstrating the importance of further mining the cofactor chemical space. Because NRC-02-ES featured both good activity toward simple synthetic cofactors, in particular P3NA-OMe^+^, and largely attenuated binding affinity toward native cofactor (apparent *K*_M_ of NAD^+^ 10.94 mM, Supplementary Table 2), we chose this variant for mechanistic study and application demonstration.

### The ES mutations simulate NAD^+^ to facilitate enzyme conformational change

To understand the mechanism of the ES mutations, we have solved crystal structures of TS-PTDH, TS-ES, NRC-02, and NRC-02-ES (Supplementary Table 4). Apo structures were obtained for all variants. Crystals with bound NAD^+^ could only be obtained for TS-PTDH and TS-ES.

Zou *et al.* showed that the TS-PTDH apo protein can exist in an “open” conformation (Protein Data Bank (PDB) ID: 4EBF, chain E), and NAD^+^ binding is correlated with the “closed” conformation (PDB ID: 4E5N)^43^. Our structures also captured these two states (Supplementary Table 4). NAD^+^ is held at the cleft between the substrate binding domain (SBD) and the cofactor binding domain (CBD) (Fig. 3A). Binding of NAD^+^ helps to bring the two domains closer, because it organizes an interaction network that joins both sides of the cleft (Fig. 3B). Specifically, the CBD includes the conserved Rossmann fold and forms extensive interactions with NAD^+^, particularly with its adenosine monophosphate (AMP) moiety. The SBD includes the K76 residue which is recruited by the NAD^+^ pyrophosphate moiety via polar contacts (Fig. 3B). This K76-NAD^+^ interaction draws the SBD to pivot closer to the CBD around a hinge between them. Such motion is characterized as the “rigid body rotation” commonly observed for diverse enzymes upon ligand binding^49^.

**Fig. 3.**
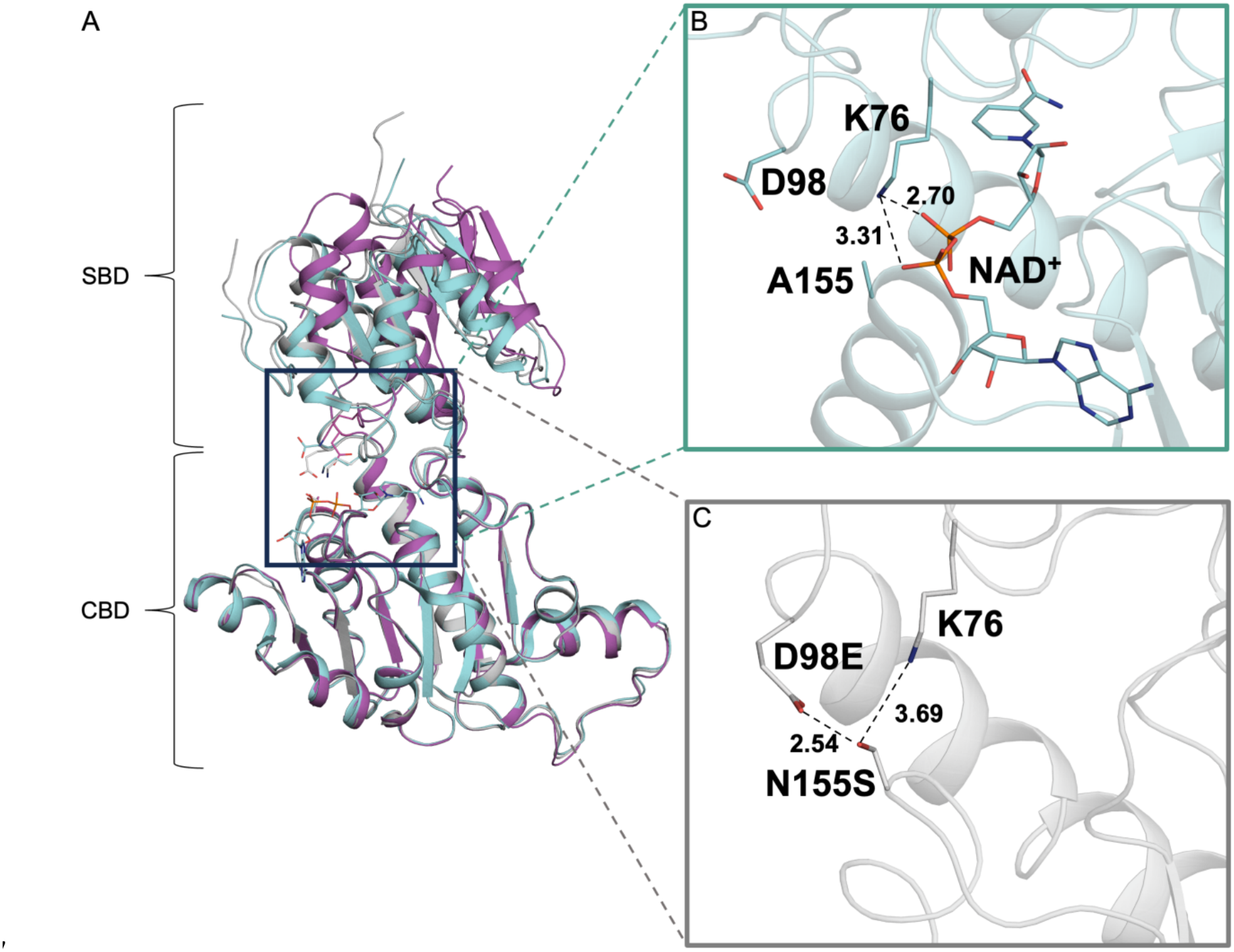
Crystal structures of NRC-02-ES apo, TS-PTDH apo, and TS-PTDH with NAD^+^ bound. Substrate binding domain (SBD), Cofactor binding domain (CBD) A) TS-PTDH apo (purple, PDB ID: 4EBF, chain E^43^) is observed in the open conformation, offset from the TS-PTDH crystal with NAD^+^ bound (cyan, PDB ID: 9PR2), which is in the closed conformation. The structure of NRC-02-ES apo’s closed chain (gray, PDB ID: 9PU9, chain A) aligns with TS-PTDH’s closed state. B) In the TS-PTDH crystal with NAD^+^, K76 forms polar contacts with the NAD^+^ pyrophosphate, supporting the ligand during catalysis and increasing the propensity of sampling the enzyme’s closed state. The distances are shown in Å. C) In the NRC-02-ES structure, a hydrogen bonding network between D98E, N155S, and K76 pulls K76 down into the same position as seen in B), suggesting ES mutations stabilize conformational change to the closed state even in the absence of pyrophosphate.

The overall structure for NRC-02-ES apo (PDB ID 9PU9, chain A) matches the closed conformation of TS-PTDH with NAD^+^ bound (Fig. 3A). A hydrogen-bonding triad is formed between K76 and the ES mutations (D98E and N155S residues), where D98E orients N155S for bonding to K76 (Fig. 3C). (Though TS-PTDH has A155, NRC-02 has A155N, and NRC-02-ES therefore has N155S.) K76 and D98E are located in the SBD, while N155S is located in the CBD. Therefore, as a result of the newly formed hydrogen-bonding network among these three sites, the cleft between two domains is narrowed. Remarkably, the pose for K76 in NRC-02-ES apo matches precisely with what is seen in the TS-PTDH closed structure with NAD^+^ bound (Fig. 3B, 3C), which is also observed in the TS-ES apo structure (Supplementary Table 4, PDB ID: 9PUC). This suggests that the ES mutations closely resemble the pyrophosphate of NAD^+^ in positioning the K76. This exact position of K76 may be important for catalysis: If K76 is not pulled toward the CBD close enough, the loop that moves along with K76 may not effectively shield the active site from solvent, which is required for catalysis^43^. If K76 is pulled too close to the CBD, then the closure will be too tight, resulting in a distorted active site with misoriented catalytic residues. Compared to structures of TS-PTDH, NRC-02-ES’s closed conformation preserved the native-like positioning of the catalytic triad R237-E266-H292 (Supplementary Fig. 4).

While phosphates are a key element to build interactions in biology, it is advantageous to avoid them in simple synthetic NRC design to increase stability, decrease cost, enable cell permeability, and resist biodegradation. Here, directed evolution presented us an elegant solution that allows PTDH to use the simple synthetic NRCs in a similar fashion as the phosphate-containing nucleotide cofactors. This mechanism is corroborated by the experimental data that ES mutations increased PTDH’s activity toward a range of NRCs agnostically.

Conversely, adding ES mutations on NRC-01 and NRC-02 decreased the enzyme’s apparent *k*_cat_ for nucleotide cofactors NAD^+^ and NADP^+^ (Supplementary Table 2). This is consistent with our proposed mechanism, because these cofactors have pyrophosphate to promote conformational change in turnover. This renders ES’s function redundant and even interfering. Both open and closed conformations are integral steps of the catalytic cycle. It is possible that the combination of ES mutations and pyrophosphate recruit K76 too strongly, hindering enzyme opening. This hypothesis is supported by the structure of TS-ES with NAD^+^ bound (Supplementary Fig. 5), which shows K76 can simultaneously hydrogen bond with both N155S and the NAD^+^ pyrophosphate.

It is challenging to design the constellation of hydrogen bonding networks with strength, geometry, and position fine-tuned for optimal enzyme conformational dynamics. Without simultaneously targeting multiple residues followed by the ultrahigh-throughput growth selection in vivo, we could not have obtained the highly synergistic D98E-N155S-K76 triad, where all three sites were targeted in mutagenesis.

### Molecular dynamics simulations reveal the conformational effects of ES mutations

Although NRC-02-ES is able to resume the closed conformation without being prompted by cofactor binding, it is also observed in the open conformation (Supplementary Fig. 6 and 7). Additionally, without the ES mutations, TS-PTDH and NRC-02 apo enzymes were observed to adopt the closed conformation (Supplementary Table 4, PDB IDs: 9PR0, 9PRV). These mixed closed and open poses were also reported previously^43^, suggesting the enzyme innately cycles between the two states.

While crystal structures provided snapshots of conformational change, we next sought to study the effect of ES mutations on dynamic conformational ensembles of PTDH. We performed Gaussian accelerated molecular dynamics (GaMD) simulations^59^ on TS-PTDH, NRC-02, and NRC-02-ES in the apo form. GaMD enhances conformational sampling by introducing a harmonic boost to the overall and dihedral potentials, allowing sampling of rare hinge-opening events that are difficult to observe over accessible timescales. Each system was simulated for 500 ns across three independent replicates.

Across all systems, three order parameters were used to quantify the key motions governing domain motion: the interdomain heavy-atom distance (D_cleft_) between the substrate binding domain (SBD) and cofactor binding domain (CBD) (Supplementary Fig. 8); the hinge opening angle (θ), which represents the rigid body motion of the protein as it explores its conformational space; and the SBD root mean square deviation (RMSD) relative to the reference state (see Methods). While distinguishing between closed and open conformations in the apo state is non-trivial, a consistent, high-population density basin near the crystallographic closed geometry across all replicates supports interpreting the low-D_cleft_ region as the closed ensemble.

TS-PTDH and NRC-02 exhibited broad conformational sampling, with the bulk of the D_cleft_ values ranging from 3.5 Å to 6 Å and hinge angles reaching 25–30°, consistent with a high degree of flexibility in the apo form (Fig. 4A, B, D, E, Supplementary Fig. 9). By contrast, NRC-02-ES exhibited a markedly narrower ensemble, with D_cleft_ predominantly sampling 3.5-5 Å and opening angles confined below 18° (Fig. 4C, D, E). This range of opening covers both the closed and open states captured in NRC-02-ES crystal structures. Therefore, the simulations suggest that the rigid-body rotation is reduced to more frequently sample near-closed conformations, while still reaching the functional open state (Supplementary Video 1). This is because the D98E–N155S–K76 hydrogen-bond triad provides intrinsic stabilization to lower the entropy of near-closed conformations. The reduced conformational heterogeneity in NRC-02-ES can be correlated to a more pre-organized, catalytically ready architecture, which has been shown in other enzymes obtained from directed evolution^40,60^.

**Fig. 4.**
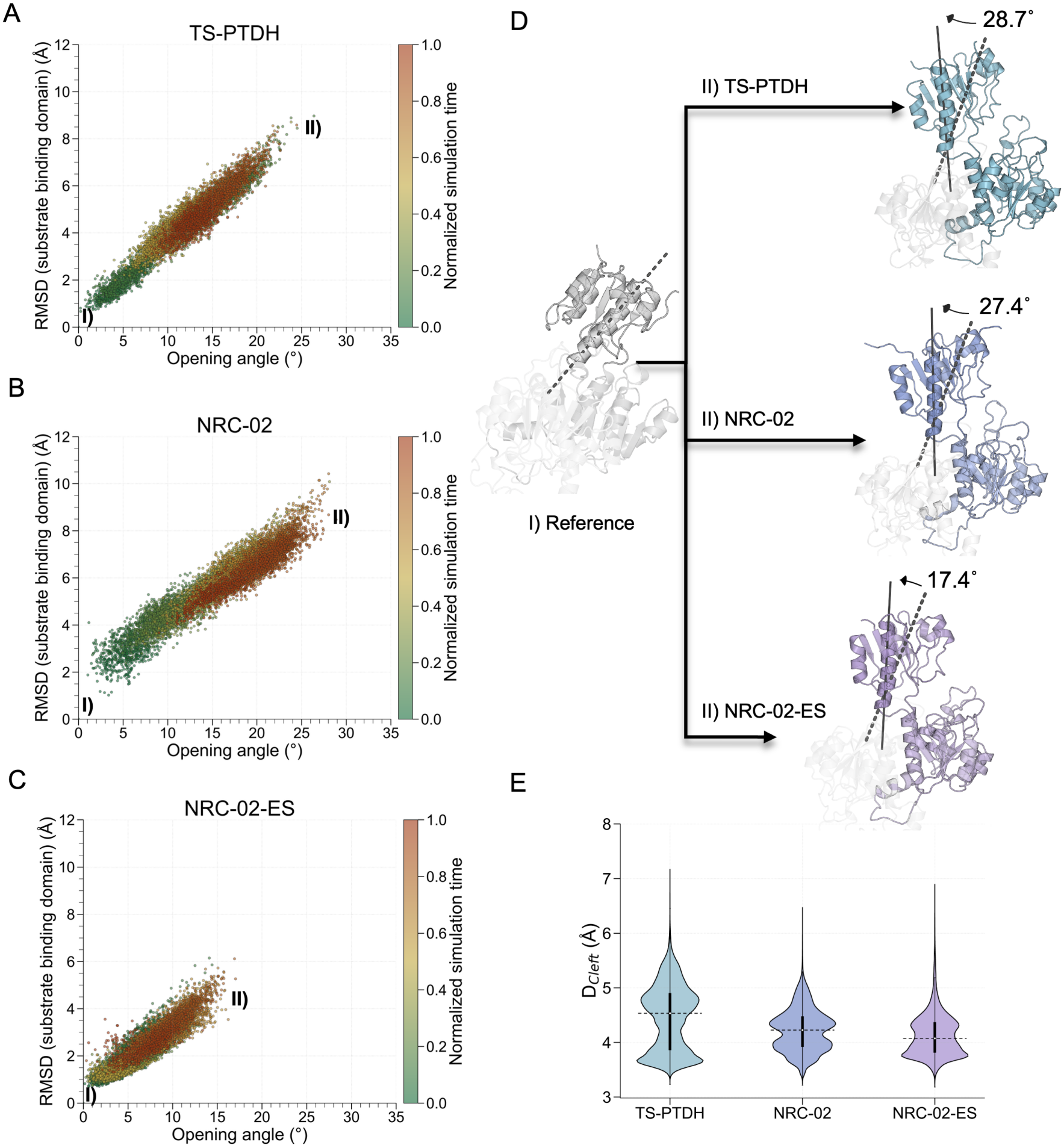
Molecular dynamics characterizes variation in domain opening in TS-PTDH, NRC-02 and NRC-02-ES. A) B) C) Scatterplots of hinge opening angle versus substrate-binding-domain (SBD) RMSD for TS-PTDH, NRC-02, and NRC-02-ES apo simulations. Points are colored by normalized simulation time. TS-PTDH and NRC-02 explore a broad range of domain openings, whereas NRC-02-ES remains confined to a narrower, more closed conformational space. D) Representative structures illustrating the maximum sampled opening angles (state II) for each variant, aligned to the same closed-state reference (state I). NRC-02-ES exhibits a substantially reduced opening motion relative to TS-PTDH and NRC-02, indicating the restrictive effect of the ES mutations on the SBD. E) Aggregate violin plots of interdomain distance (D_cleft_) across triplicates. NRC-02-ES exhibits a compressed distribution with density concentrated at smaller D_cleft_ values, indicating a preferential sampling of near-closed conformations, even in the apo state.

### Establishing Simple Synthetic NRC-Dependent Reducing Power in Vivo

Two-tailed *t*-tests were used to determine statistical significance (*\**: *P* < 0.05. ****: *P* < 0.0001. ns: not significant). D) Validation of NRC-dependent growth in *E. coli* Δ*phoA*Δ*phoB*Δ*ushA*Δ*pncC*Δ*phnI*::*kan* with pQF-XenA and phosphite supplementation. When cells express sfGFP instead of PTDH, cell growth is low due to lack of phosphate. Without BNA^+^, cells expressing NRC-02-ES grow slightly due to low-level endogenous cofactor utilization, but with 12 mM BNA^+^ supplementation, cell growth is more robust, indicating a BNA-dependent growth response. Three biological replicates are shown. Pt: phosphite; Pi: phosphate; Ox: oxidized; Re: reduced; KIP: ketoisophorone; NAD(P)H: reduced nicotinamide adenine dinucleotide (phosphate); NRCH: reduced noncanonical redox cofactor; HIP: 4-hydroxyisophorone; P3NA-OMe^+^: 1-(3-(4-methoxyphenyl))propylnicotinamide bromide; LVR: levodione reductase from *C. aquaticum*; XenA: enoate reductase from *P. putida*; ADH: alcohol dehydrogenase from *Ralstonia sp*.

Kinetic parameters were determined with NAD^+^ and NADP^+^ for NRC-01-ES, LY-13-ES, and NRC-02-ES (Supplementary Table 2). The ES mutations do not diminish NAD(P)^+^ activity alone; LY-13-ES retains a low apparent *K*_M_ of 0.11 mM for both NAD^+^ and NADP^+^. However, the combination of ES and existing mutations on NRC-01 and NRC-02 leads to much lower activity with natural cofactors. NRC-01-ES has 8 and 3-fold decreases in catalytic efficiency (apparent *k*_cat_/*K*_M_) for NAD^+^ and NADP^+^ compared to NRC-01. Similarly, NRC-02-ES has 6.6 and 5-fold decreases in catalytic efficiency for NAD^+^ and NADP^+^ compared to NRC-02. Importantly, NRC-01-ES and NRC-02-ES have apparent *K*_M_ values greater than 10 mM for NAD^+^ and NADP^+^, far higher than these natural cofactors’ in vivo concentrations^41^. Between these two PTDH variants, we chose to move forward with NRC-02-ES paired with P3NA-OMe^+^ (Fig. 2A, cofactor 16) in resting-cell biotransformation.

We again used the model reaction of KIP conversion to levodione, but moved from in vitro reactions (Fig. 2A) to resting cell reactions (Fig. 5A). The resting cell biotransformations now face a challenge where numerous NAD(P)H-dependent reactions compete for the starting substrate KIP, resulting in a multitude of different side products. If PTDH NRC-02-ES can cycle P3NA-OMe^+^ while preventing NAD(P)H accumulation, this will enable levodione production by the natural and noncanonical cofactor-promiscuous XenA (enoate reductase from *P. putida*)^55^, while avoiding formation of side product 4-hydroxyisophorone (HIP) by NADPH-dependent alcohol dehydrogenase from *Ralstonia sp.* (ADH), phorenol by NADH-dependent levodione reductase from *Corynebacterium aquaticum* (LVR), and a plethora of over-reduced products by numerous nonspecific and unidentified ketoreductases and alcohol dehydrogenases native to *E. coli*^61,62^ (Fig. 5A).

**Fig. 5.**
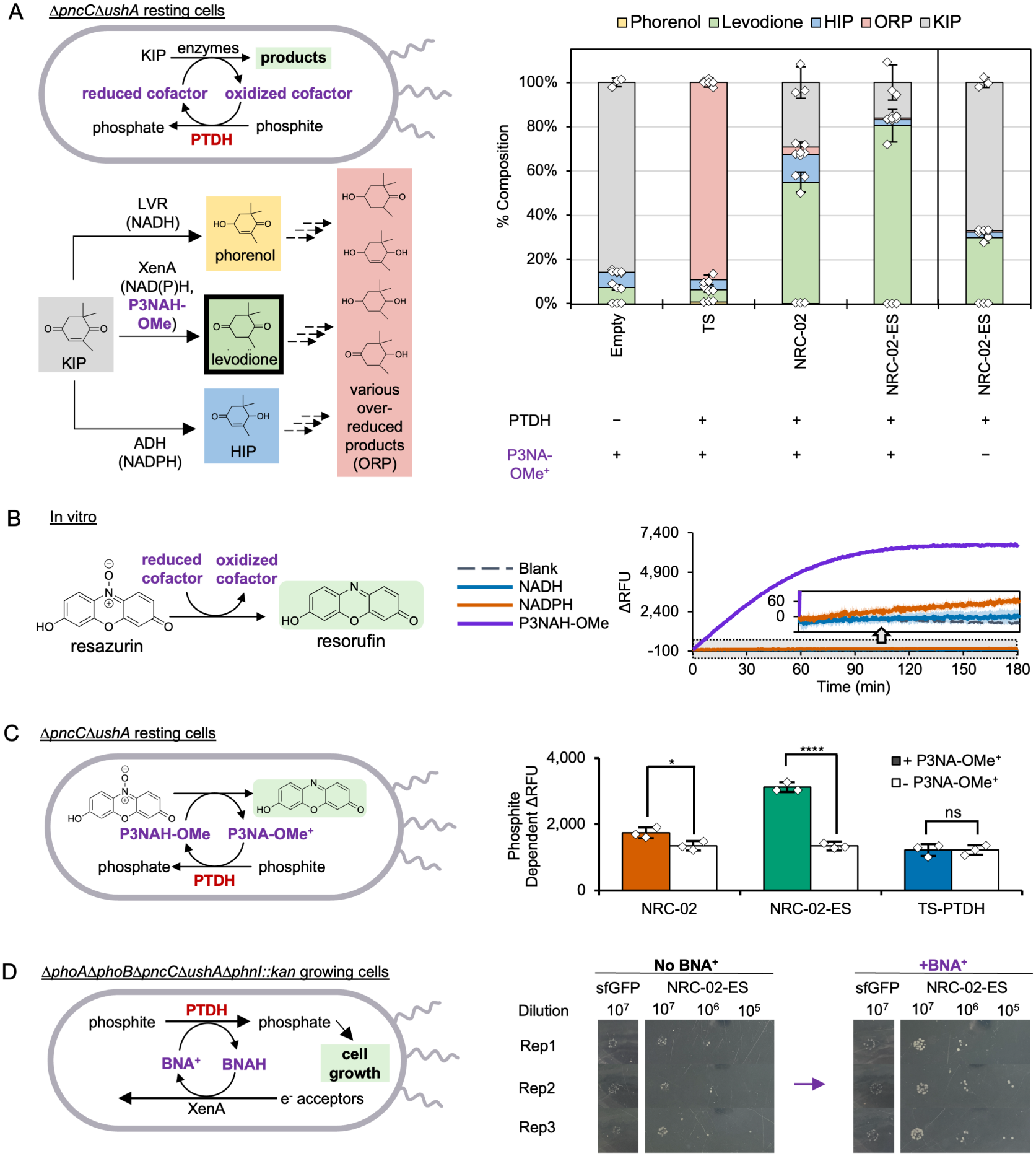
Delivery of NRC-dependent reducing power in vivo with PTDH variants. A) KIP biotransformations. Left: In resting cells, side reactions divert reducing power away from the desired product levodione. Right: Percent composition of products in *E. coli* Δ*pncC*Δ*ushA* resting cells with or without PTDH variants and 0 or 60 mM P3NA-OMe^+^ over 11 days. Reactions contained 200 mM phosphite, 200 mM NaCl, 10 mM KIP, 60 mM P3NA-OMe^+^, 10% DMSO, and resting cells at OD_600_ = 60. Resting cells express XenA, LVR, ADH and respective PTDH variants simultaneously. Levodione yield is highest with the pairing of NRC-dependent NRC-02-ES and its favored synthetic NRC P3NA-OMe^+^. Data were generated from three biological replicates (white diamonds) and error bars represent one standard deviation. Raw data is provided in Supplementary Fig. 10. B) Reduction of resazurin with purified cofactor. Resazurin (0.15 mM) was incubated with 0.60 mM P3NAH-OMe, NADH, NADPH, or no-cofactor control (Blank) in 100 mM Tris-HCl (pH 8.0) with 10% (v/v) DMSO. Resorufin fluorescence (Ex 560 nm / Em 590 nm) was monitored every 30 s for 180 min. Each replicate’s *t*_0_ value was subtracted from subsequent reads (ΔRFU); solid curves show the mean (*n* = 3 technical replicates) with shaded areas showing ± 1 standard deviation. Inset zooms in on ΔRFU from -60 to 100, to better show NADH, NADPH, and blank reads. C) Resazurin reduction as a readout for synthetic cofactor turnover by PTDH. Left: PTDH oxidizes phosphite to phosphate and reduces the synthetic cofactor P3NA-OMe⁺ to P3NAH-OMe. P3NAH-OMe in turn reduces resazurin to the fluorescent product resorufin (Ex 560 nm / Em 590 nm). A PTDH active on synthetic cofactors therefore couples phosphite oxidation to a fluorescent output, allowing synthetic cofactor turnover to be measured in whole cells. Right: Phosphite-dependent reduction of resazurin at 180 min by resting *E. coli* Δ*pncC*Δ*ushA* cells expressing NRC-02, NRC-02-ES, or TS-PTDH, with (filled) and without (open) 60 mM P3NA-OMe⁺. No-phosphite controls were subtracted from each condition to report phosphite-dependent turnover in the presence of the synthetic cofactor. Cells at OD_600_ 5.0, 12.5% DMSO, 3.125 µg/mL polymyxin B, 0.3 mM resazurin, 37 °C; samples diluted 1:40 in M9 wash buffer before reading (Ex 560 / Em 590). TS-PTDH and NRC-02 show little to no phosphite dependent activity when P3NA-OMe^+^ is added. In contrast, addition of the ES mutations to NRC-02 confers greater phosphite dependent activity when P3NA-OMe⁺ is supplied. Bars are means of n = 3 technical replicates, shown as white diamonds; error bars are propagated ±1 standard deviation. *P* values for ‘with P3NA-OMe^+^’ vs. ‘without P3NA-OMe^+^’: NRC-02, *P* = 0.029; NRC-02-ES, *P* = 3.51 × 10^-5^; TS-PTDH: *P* = 0.985.

Using similar methods to our previous report^18^, resting cell biotransformations were performed in BW25113 Δ*pncC*Δ*ushA* with 200 mM phosphite, 10 mM KIP, 60 mM P3NA-OMe^+^, and 10% DMSO. PTDH, XenA, LVR, and ADH were co-expressed, and biotransformation was performed over 268 hours. The “Empty” plasmid vector lacked a PTDH variant to supply reducing power, so most (86%) KIP remained unconverted (Fig. 5A). TS-PTDH supplies reducing power to all conversion enzymes by cycling NAD(P)^+^, leading to near complete KIP conversion. However, only a small fraction of substrate transformed into levodione (5%) while the majority ended up in side products, resulting in poor atom economy. In contrast, NRC-02-ES with P3NA-OMe^+^ allows for 81% levodione production, demonstrating the pair’s utility in reducing nonspecific electron transfer in biotransformation. NRC-02-ES without P3NA-OMe^+^ yields a similar outcome to “Empty” with no PTDH in terms of large residual KIP, and the levodione yield was only 30%, confirming that the conversion indeed depended primarily on NRC. NRC-02-ES also outperformed NRC-02 in levodione production, suggesting the benefit of ES mutations. For the Empty and TS variants, product distributions were similar regardless of whether cofactor was supplied, reflecting the enzymes’ inability to take P3NA-OMe^+^ well (Supplementary Figs. 10 and 11). The relatively slow rate of biotransformation necessitates further improvement of the enzymes. Since NRC-02-ES was obtained from only one round of selection focused on only four sites, further ongoing work in our laboratory aims to cover more sequence diversity in subsequent rounds of directed evolution using the growth-based in vivo selection reported here.

We aimed to further validate PTDH NRC-02-ES’s ability to cycle P3NA-OMe^+^ in vivo. Reduction of a redox-active dye resazurin to a fluorescent product, resorufin (Fig. 5B), has been widely used to measure intracellular redox state^63^. Interestingly, we established here that this assay can be used to selectively detect NRC-redox cycling that stands out above the cellular background. When we first incubated NAD(P)H with resazurin in vitro, we found minimal resazurin reduction over the course of 180 minutes, consistent with previous literature indicating that this reaction occurs very slowly without the presence of a catalyst^64,65^ (Fig. 5B). In contrast, the reduced form of the simple synthetic NRC P3NAH-OMe reduces resazurin at a >250-fold higher rate than NAD(P)H, yielding ≥99-fold greater fluorescent signal than NADH or NADPH, which may be due to its lower oxidation potential^58^ or more facile electron transfer without impedance by the AMP moiety^66^. This kinetic difference was the basis of resolving natural versus NRC-cofactor cycling signals when we next translated this assay in vivo. We incubated the same biotransformation host mentioned above (*E. coli* BW25113 Δ*pncC*Δ*ushA*) as resting cells carrying each PTDH variant in the same condition as used in biotransformation (60 mM P3NA-OMe^+^, 200 mM phosphite). 3.125 µg/mL polymyxin B was also added to increase phosphite uptake rate as previously reported^67^. In vivo results showed that NRC-02-ES generated 132% higher phosphite-dependent resorufin fluorescent signal with versus without P3NA-OMe^+^ (Fig. 5C and Supplementary Fig. 12), while the difference was only 29% for NRC-02 and virtually zero for TS-PTDH. This data supports that P3NA-OMe^+^ is cycled in *E. coli* cells by NRC-02-ES, and the ES mutations contributed majorly to increase the cycling rate. Since in this condition NAD(P)H cannot mediate resazurin reduction fast enough to be detected, as evident by the low fluorescence for TS-PTDH (Fig. 5C), the phosphite-dependent, background resazurin reduction without NRC addition may be mediated by other *E. coli* endogenous electron carriers such as quinone or flavin mononucleotide (FMN) which received electrons from phosphite via unknown metabolic routes.

In previously described *E. coli* phosphate auxotroph cells (Δ*phoA*Δ*phoB*Δ*ushA*Δ*pncC*Δ*phnI*::*kan* with pQF-XenA transformed), NRC-02-ES’s NRC-cycling ability in vivo also translated to a higher growth rate (Fig. 5D). Like the directed evolution experiment (Fig. 1), we used BNA^+^ as the model simple synthetic NRC in cell growth study (Fig. 5D), as NRC-02-ES also exhibited a relatively high cycling activity for BNA^+^ (Fig. 2A). Cells were dotted onto agarose plates containing phosphite as the sole phosphorus source. When cells expressed sfGFP as a negative control, cell growth was low due to inability to convert phosphite into phosphate.

Importantly, cells expressing NRC-02-ES showed more robust growth with BNA^+^ supplementation in the solid medium than without NRC, suggesting that NRC-02-ES’s production of growth-essential phosphate was poorly sustained by the endogenous cofactors NAD(P)^+^, but accelerated when BNA^+^ was present.

## Discussion

In this work, we sampled sequence space via directed evolution and sampled cofactor chemical space by screening novel NRCs. In combination, these screenings yielded the first known pairing of an NRC-dependent enzyme and a simple synthetic NRC for biocatalysis, enabling cheaper and more specific electron delivery. Aside from P3NA-OMe^+^, several other novel cofactors proved to be active in channeling electrons, indicating the vast cofactor chemical space yet to be explored.

Additionally, the uncovered ES mutations modulated enzyme conformation much like the natural cofactor. This enabled activity with synthetic NRCs despite their lack of phosphate-containing moieties, which provide binding energy that stabilize the enzyme transition state and assist in driving conformational change to the catalytic closed form^44,48^. In fact, the adenosine diphosphate (ADP) moiety of NAD^+^ provides at least 8.5 kcal/mol binding energy to stabilize the transition state in TS-PTDH^48^, a significant energy contribution that truncated synthetic NRCs cannot provide. While binding of native cofactors can trigger global changes necessary for catalysis, simple synthetic NRCs are less likely to activate these changes because their smaller structures reduce available contacts for noncovalent interaction networks^68^. The novel design principle found here thus compensates for a significant shortcoming of simple synthetic NRCs and overcomes a key challenge in engineering enzymes for NRC activity. Mechanistic investigation of D98E-N155S reveals essential synergy between the mutations, and their unexpected mode of action in modulating the protein global conformation. Such mutations would have been difficult to obtain without deep navigation of the protein sequence space supported by the ultrahigh throughput of growth selection.

Molecular dynamics simulations provided insight into how the ES mutations enable this functional mimicry at the level of protein motion. Whereas crystallography captures just the time-averaged states, the simulations revealed that the D98E–N155S–K76 hydrogen-bond triad reshapes the enzyme’s conformational landscape, biasing the apo state toward near-closed conformations normally stabilized by the NAD⁺ pyrophosphate. Across all trajectories, NRC-02-ES sampled a markedly restricted range of interdomain distances and hinge angles relative to TS-PTDH and NRC-02, reflecting reduced domain mobility and a lower entropic cost for closure. The presence of stable, high-population basins near the closed-state geometry further suggests that the ES network pre-organizes the enzyme into catalytically competent conformations even without cofactor binding.

Until now, in vivo work with NRCs has been constrained to nucleotide-based NRCs, which have similar redox potentials to NADH. This can be a limitation; cofactors with alternative redox potentials are more advantageous as they can help to drive thermodynamically unfavorable reactions^56^. Kenney and coworkers determined that several of the cofactors in classes I, II, and III likely have lower redox potentials than NADH^58^. Therefore, this work opens the door to exploit the driving force of alternate-redox potential NRCs in vivo. Additionally, conformational change has been increasingly recognized as an important factor of catalysis. Advances in NMR, cryo-EM, molecular dynamics simulations, and protein design have accelerated exploration of enzymatic conformational change^69–72^. We anticipate that these advancements will facilitate conformational change engineering for NRC activity.

Notably, these active NRC-reduction PTDH variants were developed from just one round of evolution in growth selection. Even the best cycling variant, LY-13-ES, showed poor catalytic efficiencies and binding affinities for its favorite artificial cofactors, BNA^+^ and BNA-OMe^+^ (Supplementary Table 3), compared to “wild type” TS-PTDH with its native cofactor NAD^+^. We envision that continuous evolution utilizing this established growth platform will allow for the identification of more critical residues. For example, Rosetta modeling hypothesized that the shape of PTDH’s active site leads to a cofactor length preference. While in this work we obtained universal NRC-enhancing mutations, in the next rounds of selection, new local modifications may be introduced that sculpt the binding pocket for a specific cofactor.

## Methods

### Media and cultivation

*E. coli* XL1-Blue and BL21 (DE3) were cultured at 37°C in 2xYT media (16 g/L tryptone, 10 g/L yeast extract and 5 g/L NaCl). Media was supplemented with 100 mg/L ampicillin, 50 mg/L spectinomycin, or 50 mg/L kanamycin as required. MOPS minimal medium used in the growth selection experiment was composed of 1X MOPS Buffer (diluted from 10X MOPS Buffer for EZ Rich Defined Medium Kit Sterile Solution (Teknova)), 4 g/L glucose, 0.2 mM IPTG, 1.32 mM phosphite and 2 mM respective cofactors. All cell cultures were shaken at 250 rpm.

### Plasmid and strain construction

All plasmids and strains used in the study are listed in Supplementary Table 1 and Supplementary Fig. 13. Site-directed mutagenesis was done by introducing respective mutations into the primers. Fragments were obtained by PCR with PrimeSTAR Max DNA Polymerase (TaKaRa) and assembled using the Gibson isothermal DNA assembly method^73^. The construction of plasmids was done in XL1-blue. TS-PTDH was purchased as synthetic DNA (Integrated DNA Technologies, San Diego, CA).

To construct strain Δ*phoA*Δ*phoB*Δ*pncC*Δ*ushA*Δ*phnI*::*kan*, the PCR-targeting method was used to delete *phoA*, *phoB* and *phnI* in BW25113^74^. The CRISPR/Cas9 gene editing system was then applied to remove *ushA* and *pncC*^75^.

### NRC-01 library construction

The NRC-01 library was constructed by ligation method. Silent mutations were introduced into NRC-01 (P66: CCC→CCG, A159: GCA→GCC) to provide BspEI and NcoI restriction sites via mutagenesis. The mutated NRC-01 served as the template for library construction. A forward primer containing NNK codon at K76 was coupled with a reverse primer containing MNN codon at D98 and T101 to generate insert 1. The forward primer containing NNK codon at position at D98 and T101 was paired with a reverse primer containing MNN codon at N155 to provide insert 2. Then the whole insert containing NNK mutations at K76, D98, T101 and N155 was generated by SOE PCR with insert 1 and 2 as templates. The backbone was generated by PCR and digested with DpnI to remove template. The whole insert and backbone were digested with BspEI and NcoI, purified, ligated, and transformed into ElectroMAX DH10β electrocompetent cells (Invitrogen). After electroporation, cells were rescued in 600 μL SOC for 1 hour at 37°C and then transferred into 20 mL 2xYT medium containing 2 g/L glucose. A small aliquot of cell culture was spread on 2xYT agar plates with antibiotics to measure library size. Six single colonies were picked and sequenced to estimate the library variation. The residual cultures were shaken for another 10 hours until library DNA extraction. The library DNA was sequenced for Q_pool_ analysis^76^. The library size of NRC-01 was 2 × 10^7^ compared to the theoretical size (20^4^). The Q_pool_ values of >0.85 confirmed the quality of the library (Supplementary Fig. 14).

### Synthesis methods of noncanonical redox cofactors

Synthesis methods, ^1^H NMR, and ^13^C NMR for BNA^+^, BNA-OMe^+^ (para-), BNA-CF_3_^+^, P2NA^+^, P2NA-OH^+^, P2NA-CF_3_^+^, and P3NA^+^ are described by Kenney *et al.*^58^. ^1^H NMR and ^13^C NMR for P3NA-OMe^+^ are also described by Kenney et al.^58^ Synthesis methods and ^1^H NMR for BANA^+^ are described in Saleh et al.^39^ BAP^+^, BAA^+^, and mCH_2_Am^+^ were a generous gift from Dr. Caroline E. Paul (Delft University of Technology); synthesis methods, ^1^H NMR, and ^13^C NMR for BAP^+^, BAA^+^, and mCH_2_Am^+^ are described by Paul *et al.* and Kailing *et al.*^77,78^ Other synthesis methods, ^1^H NMR, and ^13^C NMR spectra are described in Supplementary Method 1 and Supplementary Fig. 15-27.

### Growth selection of PTDH libraries to utilize BNA^+^

The plasmid pQF-XenA was transformed into electrocompetent Δ*phoA*Δ*phoB* Δ*ushA*Δ*pncC*Δ*phnI*::*kan* cells. The resultant strain was transformed with respective NRC-01 libraries. 600 μL SOC medium was immediately added to the cuvette and cell suspensions were cultured in 2 mL tubes, shaking at 37°C for 1 hour. Then the transformed cells were transferred into 20 mL 2xYT medium with antibiotics (100 mg/L ampicillin and 50 mg/L spectinomycin) in a 250 mL baffled flask and kept shaking at 37°C until the OD_600_ reached 0.6. The culture was induced with 0.2 mM IPTG and shaken for another 4 hours at 30°C.

Due to phosphate contamination, experiments past this point were done with plastic labware (no glass). Cell pellets were collected from 1 mL of respective culture, washed 5 times with 1X MOPS buffer (prepared from 10X MOPS Buffer for EZ Rich Defined Medium Kit Sterile Solution (Teknova)) and resuspended in 1X MOPS buffer with OD_600_ of 0.5. The cell resuspensions were inoculated (initial OD_600_ of 0.01) into phosphate-limited liquid MOPS medium containing 1X MOPS buffer, 4 g/L glucose, 1.32 mM phosphite, 0.2 mM IPTG, 2 mM noncanonical redox cofactor and antibiotics. The cultures were shaken at 30°C and optical densities were measured. The enriched library cultures showing faster growth were spread on phosphate-limited plates (same recipe as liquid medium except for the addition of 2% agarose for plate preparation) for the second-round selection at 30°C. In the second-round selection, some plated colonies were distinctly visibly larger in diameter than others, and these bigger colonies were picked for sequencing and characterization.

### Characterization of PTDH variants using cofactor cycling assay

The cycling assay with purified PTDH protein was conducted at 30°C while shaking at 250 rpm for 74 hours. The reaction mixture was composed of 100 mM MOPS (pH 7.6), 10 mM KIP, 100 mM phosphite, 10 μM *Ts*OYE, 50 μM PTDH (except for the experiments with NRC-01 with BANA^+^ and 1-(4-methoxy)phenethylnicotinamide (P2NA-OMe^+^), for which only 31.8 μM NRC-01 was supplied), 20 mM cofactor and 12% DMSO.

GC-FID analysis was performed on an Agilent 6890 gas chromatograph equipped with a flame ionization detector. Separation was performed using an Agilent DB-WAX column (30 m × 0.25 mm × 0.5 μm). Helium was used as the carrier gas. The inlet and detector were held at 250 and 300°C, respectively. 2 μL of the sample was injected with a 5:1 split ratio. The oven was held at 170°C for 2 minutes and then ramped at 10°C/minute to 200°C. Then the oven was ramped at 30°C/minute to 230°C and held for 0.5 minutes.

### Protein expression and purification

For protein purification, plasmids were transformed into BL21(DE3). A single colony was inoculated into 2xYT liquid with 100 mg/L ampicillin and cultured at 37°C. When the OD_600_ reached 0.8, 0.5 mM IPTG was added to induce protein expression at 30°C. Cells were collected after 20 hours and protein was purified using the HisPur Ni-NTA Superflow Purification System according to the manufacturer’s instructions (Thermo Fisher). Protein concentration was measured by Bradford assay before storage at -80°C with 20% glycerol.

### Kinetic parameter determination of PTDH variants

The reaction (100 μL) was performed in 100 mM MOPS buffer (pH 7.25) containing 10 mM sodium phosphite and varied cofactor concentrations for respective cofactors (BNA^+^, BNA-OMe (meta*-*)^+^, P3NA-OMe^+^, NAD^+^, NADP^+^, NMN^+^). Protein was added to the reaction mixture to start the reaction. The assay was done in a 96-well plate at 25°C. The absorbance variation detected by the spectrophotometer was used to calculate the reaction velocity. The kinetic parameters were calculated by fitting to the Michaelis-Menten equation. For PTDH variants that could not be saturated with the cofactor tested, linear regression was performed on the initial velocity versus cofactor concentration, and the apparent *k*_cat_/*K*_M_ was calculated with the slope divided by enzyme concentration.

The molar extinction coefficients used were 7.254 mM^-1^ cm^-1^ for BNAH^55^, 6.22 mM^-1^ cm^-1^ for NADH and NADPH^19^, 4.89 mM^-1^ cm^-1^ for NMNH^19^, and 7.768 for P3NAH-OMe^58^. Kenney et al. report a molar extinction coefficient of 8.047 for BNAH-OMe (para-)^58^, and BNAH-OMe (meta-) was assumed to have the same molar extinction coefficient. BNAH, BNAH-OMe, and P3NAH-OMe production were measured at 360 nm, while NADH, NADPH, and NMNH production were measured at 340 nm.

### PTDH total turnover (TTN) determination

To determine the TTN, 1 μM LY-13-ES was incubated with 100 mM MOPS pH 7.6, 50 mM KIP, 20 μM *Ts*OYE, 100 mM phosphite and 75 mM BNA^+^. The assay was performed at 30°C with shaking at 250 rpm. Samples were taken at different time points and subjected to GC analysis as above.

### Gene cloning and protein purification for crystallization

PTDH, the thermostable parent and its variants, were re-cloned into pMCSG53 expression plasmid with cleavable His_6_-tag. *E. coli* cells harboring plasmids incorporating the constructs were cultured in LB medium supplemented with ampicillin (100 µg/mL) at 37°C. When the optical density at 600 nm reached 0.8, cultures were transferred to 4°C for 1 hour and isopropyl β-D-1-thiogalactopyranoside (IPTG) was added to a final concentration of 0.4 mM for overnight induction at 18°C. Cells were harvested by centrifugation, disrupted by sonication, and the insoluble cellular material was removed by centrifugation. PTDH proteins were purified using Ni-NTA (Qiagen) affinity chromatography with the addition of 5 mM β-mercaptoethanol in all buffers. The proteins were digested with 0.15 mg TEV protease per 20 mg of purified protein for 16 hours at 4°C, and then passed through a Ni-NTA column to remove both the TEV protease and cleaved N-terminal tags. The final step of purification was size-exclusion chromatography on HiLoad 16/60 Superdex 200pg column (GE Healthcare) in 25 mM HEPES buffer pH 7.6, 150 mM NaCl and 1 mM TCEP. The proteins were concentrated on Amicon Ultracel 30K centrifugal filters (Millipore) to about 30 mg/ml concentration.

### Protein crystallization

The initial crystallization conditions of PTDH (at 12 mg/ml concentration) were determined with a sparse crystallization matrix at 16°C temperature using the sitting-drop vapor-diffusion technique using MCSG crystallization suite (1-4 screens) (Anatrace) and NeXtal PACT crystallization screen (Molecular Dimensions). The crystals were obtained typically after 3-day incubation from multiple conditions, mostly from MCSG1. Crystals selected for data collection were briefly soaked in crystallization buffer with addition of 5 -15% ethylene glycol as cryo-protectant and then flash-cooled in liquid nitrogen. PTDH was preincubated on ice with 4 mM NAD for 1 hour before co-crystallization. Removal of NAD from purified PTDH proteins was required for parent and ES variants to obtain crystals without the ligand. 5 mg of the protein was incubated with 1 ml of activated charcoal (20-40 mesh particle size, granular) (Sigma) at 4°C for one hour and then passed through 0.02 µm Antop 10 Plus filter (Whatman).

### Data collection, structure determination and refinement

Single-wavelength X-ray diffraction data were collected at 100 K temperature at the Stanford Synchrotron Radiation Lightsource (SSRL) (BL9-beamlines) and the National Synchrotron Light Source II (NSLS-II) (17-ID-2 and 19-ID beamlines). The intensities were integrated and scaled with the HKL3000 suite^79^. The protein structures were determined by molecular replacement using HKL3000 suite incorporating MOLREP program^80^ and the structure of thermostable PTDH in complex with NAD (4E5N PDB entry)^43^ as the starting model. Several rounds of manual adjustments of structure models using COOT^81^ and refinements with Refmac program^82^ from CCP4 suite^83^ or Phenix^84^ were done. The stereochemistry of the structure was validated with Phenix suite^84^ incorporating MOLPROBITY^85^ tools. A summary of data collection and refinement statistics is given in Supplementary Table 4.

### Coordinates and alignment

Atomic coordinates and structure factors for the PTDH protein structures were deposited into the Protein Data Bank as 9PR0 (TS-apo), 9PR2 (TS-NAD), 9PRV (NRC-02-apo), 9PU9 (NRC-02-ES-apo), 9PUC (TS-ES-apo), and 9PU6 (TS-ES-NAD).

To generate figures, PTDH structures were aligned along the cofactor binding domain, residues 100 to 291^43^.

### Rosetta modeling of PTDH variants with cofactors

The protein models of LY-7 and LY-13 and their variants for the closed conformation of PTDH were taken from our previous study, which used the PDB ID 4E5N as the template^18^. For the open conformation models, we used the same method, but with the open conformation crystal structure (PDB ID: 4EBF) from the same crystallography study as the template^43^. The models of the nicotinamide biomimetics used in the computational studies (BNA^+^, P2NA^+^, P3NA^+^, and P3NA-OMe^+^) were first constructed in GaussView and then the conformational library for each cofactor was generated using Spartan^86,87^. The initial placement of the cofactors was based on the shared moieties and the final predicted structures were generated with Rosetta’s Monte Carlo method of calculating the optimal binding pose in the active site. About 30 output predicted structures passed our geometric and Rosetta energy score filters out of a total of 2000 predicted structures for each enzyme-cofactor pair. For the visualization of the filtered binding poses, the ten lowest-energy poses with respect to total energy were used. However, all the structures that passed the filter were considered for analysis.

### Molecular dynamics simulations of TS-PTDH, NRC-02, NRC-02-ES

The PDB files for TS-PTDH (4E5K) were obtained from the Protein Data Bank, while NRC-02 and NRC-02-ES were resolved (Supplementary Table 4). The structures were processed and prepared using Schrödinger Maestro^88^. Missing hydrogens were added, and protonation states of titratable residues were set at physiological pH 7.4 using the Protein Preparation Tool. The tleap module in the AMBER22 software suite^89^ was used to parametrize the standard residues with the ff14SB protein forcefield. The protein was then solvated in a truncated rectangular TIP3P water model in a rectangular solvent box. Na^+^ and Cl^-^ ions were used to set the ionic concentration to 100 mM, and excess Na^+^ ions were used to neutralize the overall charge.

Molecular dynamics simulations were performed using the AMBER22 software suite. The first energy minimization was performed by placing harmonic restraints of 10 kcal mol⁻¹ Å⁻² on all heavy atoms, followed by an unrestrained minimization, both using the steepest descent algorithm. The system was gradually heated from 10 K to 300 K over 10 ns in NVT conditions, followed by equilibration in multiple relaxation steps transitioning from the NVT ensemble to the NPT ensemble, for a total of 20 ns. Temperature and pressure were maintained using a Langevin thermostat (5.0 ps⁻¹ collision frequency) and a Berendsen barostat at 1 atm, respectively. Long-range electrostatics were treated using the particle-mesh Ewald (PMEMD) method with a 10 Å real-space cutoff. A 2 fs integration time step was used, and all bonds involving hydrogen atoms were constrained with the SHAKE algorithm.

To ensure sufficient exploration of the closed and open states, enhanced sampling via Gaussian accelerated molecular dynamics (GaMD) was employed^59^. From the previously equilibrated structure, three independent GaMD simulations were performed for TS-PTDH, NRC-02, and NRC-02-ES. In accordance with the dual boost GaMD protocol, an initial equilibration step of 15 ns was performed to obtain the lower and upper bounds for the boost parameters. This was followed by a 485 ns GaMD production step, where the obtained boost was applied to the overall and dihedral potentials in a dual boost setup. During the production run, frames were saved every 0.5 ps for a total of 500 ns, resulting in approximately 1,000,000 frames per simulation trajectory. All solvent and ions were stripped, and periodic boundary conditions were corrected using the autoimage command in cpptraj prior to the trajectories being taken for further analysis.

### Post-simulation analysis of molecular dynamics simulations

Trajectory post-processing was performed in Python 3.11 using the MDAnalysis library^90,91^, as part of the in-house analysis framework named PARMM, or Predicting Amino acids for mutation from Residue analysis and Machine learning and Molecular dynamics. Three observables were computed for each frame: (i) the interdomain mean heavy-atom distance D_cleft_, (ii) the opening angle of the substrate-binding domain, and (iii) the RMSD of the mobile domain relative to the closed reference frame.

To calculate D_cleft_, the first frame of the simulation was used as the reference closed state, and residues forming interdomain contacts between the substrate binding domain and cofactor binding domain were identified. Two residues were considered to be in contact when any pair of their heavy atoms was within 4.5 Å. The mean distance across all such residue pairs is the interdomain distance defined as D_cleft_ representing the cleft leading to the active site.

To calculate opening angles and RMSD, the first frame of the simulation was used as the reference closed state. The backbone carbon atoms in the cofactor binding domain were set as the reference frame’s anchor atoms (P_a,ref_), and the backbone carbon atoms in the substrate binding domain were set as the reference frame’s mobile atoms (P_m,ref_). For each trajectory frame, the optimal rotation (R_anc_, R_mob_) and translation (t_anc_, t_mob_) matrices were determined using the Kabsch algorithm, implemented via singular value decomposition (SVD). The current frame’s anchor atom coordinates (Q_a_) were first aligned to the reference (P_a,ref_).

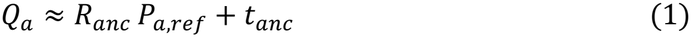

The same anchor transform was applied to the reference mobile coordinates (P_m,ref_) to yield;

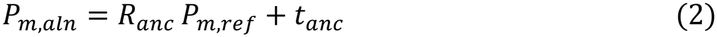

Which were then aligned to the current mobile coordinate (Q_m_) by an additional rotation R_mob_ and translation t_mob_.

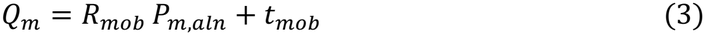

From this best fit R_mob_ the hinge opening angle is calculated as follows:

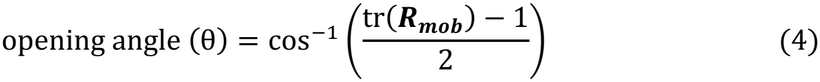

Similarly, the substrate binding domain RMSD relative to the reference frame can be calculated as such after alignment:

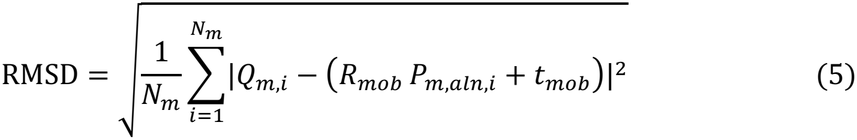

θ measures the pure rotational displacement (the “hinge opening angle”), while RMSD measures the spatial deviation of the mobile domain once global anchor motion has been removed. Representative closed, median, and open key frames were extracted from each trajectory and saved as PDBs for structural inspection and visualization. All data and figures (scatter plots, histograms, and time-colored maps) were generated using matplotlib, pandas, and NumPy libraries in Python 3.11. Key-frame visualizations and protein movies were created using PyMOL 3.0^92^.

### Biotransformation of KIP with resting cells

pQE (empty vector), pQE-TS-PTDH, pQE-NRC-02, and pQE-NRC-02 ES were each co-transformed with the plasmid pQF-XenA-LVR-ADH into Δ*pncC*Δ*ushA* competent cells. Single colonies were picked from their respective plates and inoculated into 2xYT containing antibiotics for overnight culture at 37°C. 0.5% (v/v) overnight culture was transferred into fresh 2xYT medium shaken at 37°C. The culture was induced with 0.5 mM IPTG when OD_600_ reached 0.6 and cultured for another 9 hours. Cell pellets were collected by centrifugation at 3000 rpm for 15 minutes and washed with 100 mM potassium phosphate (KPi) buffer (pH 7.5) 3 times. Then the resting cell solutions were made by resuspending the cell pellets in 100 mM KPi buffer (pH 7.5). The resting cell assay was performed in 100 mM KPi buffer (pH 7.5) with 200 mM phosphite, 200 mM NaCl, 60 mM P3NA-OMe^+^ in DMSO (or 10% (v/v) DMSO if no cofactor was added), and 10 mM KIP. The final DMSO concentration was 10%. The reaction was started at 30°C by adding resting cell solutions with a final OD_600_ of 60 and then kept shaking at 250 rpm for 268 hours. Samples were taken and centrifuged to remove the cell pellet. The supernatant was extracted with 4:1 ethyl acetate:sample, with ethyl acetate containing 200 mg/L octanol as internal standard, and analyzed by GC. Two separate sets of standard curves were run, one with 60 mM P3NA-OMe^+^ and one without, and the respective standard curves were used to quantify samples with or without P3NA-OMe^+^ supplementation. Due to a lack commercially available standards for the majority of the over-reduced products, an actinol standard curve was used to quantify all over-reduced products. Note that although we did not deliberately add cell-permeabilizing reagents, DMSO present in the resting cells experiment as a co-solvent may have contributed to substrate and cofactor access.

GC-FID analysis for resting cell biotransformation was performed on an Agilent 6890 gas chromatograph equipped with a flame ionization detector. An Agilent DB-WAX column (30 m × 0.25 mm × 0.5 μm) was used for separation. Helium was used as the carrier gas in constant flow mode with a 2.4 mL/min flow rate. The inlet and detector were held at 250 and 300°C, respectively. 2 μL of the sample was injected with a 5:1 split ratio. The oven was held at 170°C for 2 minutes and then ramped at 10°C/minute to 230°C held for 4.5 minutes.

### Reduction of resazurin with purified cofactor

Assays were run in 96-well plates (100 µL total volume) in 100 mM Tris-HCl (pH 8.0) with 10% (v/v) DMSO, 0.15 mM resazurin, and 0.60 mM P3NAH-OMe, NADH, or NADPH (*n* = 3 per condition), alongside no-cofactor blank controls. Reactions were started by adding 90 µL of resazurin mastermix to 10 µL of cofactor solution. Resorufin fluorescence (Ex 560 nm / Em 590 nm, bottom read) was measured every 30 s for 180 min at ∼22.5 °C. For each replicate, the initial reading (*t*_5_) was subtracted from all subsequent timepoints to obtain ΔRFU, and results are plotted as mean ± standard deviation. Solid curves show the mean (*n* = 3 technical replicates) with shaded areas showing ± 1 standard deviation.

### Resting cell phosphite-dependent resazurin reduction assay

*Escherichia coli* BW25113 Δ*pncC*Δ*ushA* overexpressing NRC-02, NRC-02-ES, TS-PTDH or an empty vector were grown to OD_600_ 3.5–4.0 and harvested by centrifugation (3000 × *g*, 10 min, room temperature), washed twice in 10 mL M9 wash buffer (M9 salts, no glucose), and resuspended in M9 wash buffer to OD_600_ of 12.5. Assays were performed in 2 mL polypropylene deep-well plates. Washed cells were diluted to OD_600_ of 5 in M9 wash buffer containing 300 µM resazurin (from a 10 mM stock in water), 3.125 µg/mL polymyxin B sulfate (≥6,000 USP units/mg; Sigma-Aldrich P1004; from a 2.5 mg/mL stock in water), and either 60 mM P3NA-OMe^+^ (from a 500 mM stock in DMSO) or an equal volume of DMSO alone for the no-cofactor control, to a pre-phosphite volume of 144 µL per well. All wells therefore contained 12.5% (v/v) DMSO. The assay was performed in all four combinations of ± P3NA-OMe^+^ and ± phosphite, with *n* = 3 technical replicates per combination. Plates were sealed with aluminum seals and shaken at 37 °C, 400 rpm for 40 min before the first read. At each timepoint, plates were briefly removed from the shaker and 5 µL of each cell suspension was transferred into 195 µL of M9 wash buffer in a black, non-treated, flat-bottom 96-well polypropylene microplate (Greiner Bio-One 655209; Fisher Scientific 07-000-110). Fluorescence was measured on a SpectraMax M3 plate reader (Molecular Devices) at excitation 560 nm, emission 590 nm, with a 590 nm cutoff filter. A pre-phosphite read was taken after the 40 min incubation. Immediately afterwards, 36 µL of 1 M sodium phosphite was added to each plus-phosphite well and 36 µL of M9 wash buffer to each minus-phosphite well, giving 200 mM phosphite in a final volume of 180 µL. Plates were resealed and returned to the shaker, and further samples were taken and read as above at 1, 2, 3 and 4 h after addition. For each well, the pre-phosphite read was multiplied by 0.8 to account for the 1.25-fold dilution on phosphite addition and subtracted from every subsequent read of that well, giving ΔRFU. Every plus-phosphite condition was paired with an otherwise identical minus-phosphite control that received M9 wash buffer in place of phosphite at *t* = 0. At each timepoint, the phosphite-dependent component of resazurin reduction was calculated as ΔRFU (+phosphite) − ΔRFU (−phosphite), subtracting the M9 control from its matched phosphite-spiked pair. Error bars show propagated standard deviation (*n* = 3 technical replicates).

### BNA-dependent cell growth rescue

pQF-XenA was co-transformed with either pQE-sfGFP or pQE-NRC-02-ES into strain Δ*phoA*Δ*phoB*Δ*ushA*Δ*pncC*Δ*phnI*::*kan* via electroporation. A single colony was inoculated into 4 mL 2xYT medium with antibiotics (200 mg/L ampicillin, 50 mg/L kanamycin, and 57.5 mg/L spectinomycin) and shaken for at least 16 hours at 30°C. After this point, further experimental steps were carried out with plastic, not glass, to avoid phosphate contamination, including filtering media to sterilize rather than autoclaving using glassware. Cell pellets were collected from 0.8 mL overnight culture and washed 6 times with 1X MOPS buffer (prepared from 10X MOPS Buffer for EZ Rich Defined Medium Kit Sterile Solution (Teknova)). Resuspended culture was prepared by adding 0.8 mL 1X MOPS and diluted to cell densities of 10^4^, 10^5^, 10^6^, and 10^7^. 2 μL of diluted cells were plated on 1.5% agarose plates containing 1X MOPS Buffer, 4 g/L glucose, 0.5 mM IPTG, 8 mM phosphite, 200 mg/L ampicillin, 57.5 mg/L spectinomycin, and either 12 mM BNA^+^ dissolved in 200 mM Tris base or water as ‘no BNA’ control. Plates were incubated at 30°C and photographed to document growth. Three biological replicates are shown.

## Reporting summary

Further information on research design is available in the Nature Portfolio Reporting Summary linked to this article.

## Data availability

Information on the strains and plasmids used in this study is available in Supplementary Data. All data generated in this study are provided in the Supplementary Information. Source Data are provided with this paper.

## Code availability

Code for this manuscript is publicly accessible on Zenodo (https://doi.org/10.5281/zenodo.17783785)^93^.

## Acknowledgements

H.L., Y.P. M.L.D. H.J.C.N., and W.B.B. acknowledge support from the National Science Foundation (NSF) (Award no. 2328145, 2452698), the National Institutes of Health (NIH) (Award no. 1R35GM153401-01), and Sloan Research Fellowship. E.L. and J.B.S. acknowledge the funding of the National Institute of Environmental Health Sciences (Grant no. P42ES004699), the NIH (Grant no. R01 GM 076324-11), and the NSF (Grant nos. 1627539, 1805510, and 1827246).

The eBERlight program is funded by the U.S. Department of Energy, Office of Biological and Environmental Research at the Advanced Photon Source (APS), a U.S. DOE Office of Science User Facility, supported by the U.S. DOE, Office of Basic Energy Sciences, under Contract No. DE-AC02-06CH11357. 17-ID-2 and 19-ID beamlines of the National Synchrotron Light Source II are supported by the DOE Office of Science and operated for the DOE Office of Science by Brookhaven National Laboratory under Contract No. DE-SC0012704. “Use of the Stanford Synchrotron Radiation Lightsource, SLAC National Accelerator Laboratory, is supported by the U.S. Department of Energy, Office of Science, Office of Basic Energy Sciences under Contract No. DE-AC02-76SF00515. The SSRL Structural Molecular Biology Program is supported by the DOE Office of Biological and Environmental Research, and by the National Institutes of Health, National Institute of General Medical Sciences (P30GM133894). The contents of this publication are solely the responsibility of the authors and do not necessarily represent the official views of NIGMS or NIH.”

The work (proposal: 10.46936/10.25585/60012415) conducted by the U.S. Department of Energy Joint Genome Institute (https://ror.org/04xm1d337), a DOE Office of Science User Facility, is supported by the Office of Science of the U.S. Department of Energy operated under Contract No. DE-AC02-05CH11231. We acknowledge Dr. Caroline E. Paul (Delft University of Technology) for the generous gift of some synthetic NRCs (see Methods).

## Author information

These authors contributed equally: Yu Ping, Minh-Anh L. Dinh, Karissa C. Kenney. Deceased: Jerzy Osipiuk.

## Contributions

H.L. conceived the research. Y.P. performed the growth selection. Y.P. and M.L.D. performed cofactor scope screening experiments. K.C.K., T.P.L., H.J.C.N., S.S.M., and G.A.W. synthesized and characterized the cofactors. E.L., J.B., and J.B.S. performed and analyzed the Rosetta modeling results. J.O., C. Chang, M.E., A.J., K.M., and Y.Y. performed, analyzed, and supported the crystallography experiments. P.R.B. and S.-H.A. performed and analyzed the molecular dynamics simulations. W.B.B and M.L.D. performed and analyzed the KIP biotransformation experiments. H.J.C.N. and T.M.W. performed the resazurin experiments. M.L.D. performed the BNA growth revalidation. C. Chuayiuso helped with the protein purification. K.B. helped with cell culturing and protein purification. W.B.B helped with the GC analysis. All authors wrote the manuscript.

## Ethics declarations Competing interests

The authors declare no competing financial interests.

## Notes

### Competing Interest Statement

The authors have declared no competing interest.

