## Supplementary Information for "Enzyme Pre-organization Enables In Vivo Redox Cycle Using Synthetic Cofactors"

[1]Department of Chemical and Biomolecular Engineering, University of California, Irvine, Irvine, CA 92697, United States. [2]Department of Chemistry, University of California, Irvine, Irvine, CA 92697, United States. [3]Genome Center, University of California, Davis, Davis, CA 95616, United States. [4]eBERlight, Argonne National Laboratory, X-ray Science Division, 9700 S. Cass Ave., Lemont, IL 60439, USA. [5]Structural Biology Center, X-ray Science Division, Argonne National Laboratory, Lemont, IL 60439, USA. [6]Department of Chemical Engineering, University of California, Davis, Davis, CA 95616, USA. [7]Department of Pharmaceutical Sciences, University of California, Irvine, Irvine, CA 92697, USA. [8]The US Department of Energy Joint Genome Institute, Lawrence Berkeley National Laboratory, Berkeley, CA 94720 USA. [9]Department of Chemistry, University of California, Davis, Davis, CA 95616, United States. [10]Department of Biochemistry and Molecular Medicine, University of California, Davis, Davis, CA 95616, United States. [11]Department of Molecular Biology and Biochemistry, University of California, Irvine, CA 92697, United States. [12]Department of Biochemistry and Molecular Biology, University of Chicago, Chicago, IL, 60367, USA. [13]UCI Center for Synthetic Biology (CSB), University of California, Irvine, CA 92697-3900, United States. [14]Department of Biological Chemistry, University of California, Irvine, Irvine, CA 92697-3900, United States. [15]These authors contributed equally. [*]Corresponding author.


#### Supplementary Information

##### A. Supplementary Tables, Methods, Figures, and Video


Supplementary Table 1. Strains and plasmids used in this study.
Supplementary Table 2. Apparent kinetic parameters of PTDH mutants with $NAD^+$ and $NADP^+$.
Supplementary Table 3. Apparent kinetic parameters of PTDH mutants with $BNA^+$, $BNA\text{-}OMe^+$ (meta-), and $P3NA\text{-}OMe^+$.
Supplementary Table 4A. Data processing and refinement statistics for TS and NRC-02.
Supplementary Table 4B. Data processing and refinement statistics for NRC-02-ES and TS-ES.

Supplementary Method 1. Synthesis methods of noncanonical nicotinamide cofactors.

Supplementary Fig. 1. Cell growth of NNK library cultures in growth selection with no cofactor supplemented.
Supplementary Fig. 2. Activity of PTDH variants with simple synthetic NRCs.
Supplementary Fig. 3. Total turnover number (TTN) measurement of LY-13-ES with $BNA^+$.
Supplementary Fig. 4. Catalytic triad residues of TS-PTDH and NRC-02-ES.
Supplementary Fig. 5. TS-ES structure with $NAD^+$ bound.
Supplementary Fig. 6. Global view of open and closed NRC-02-ES monomers.

Supplementary Fig. 7. Close-up view of open and closed NRC-02-ES monomers.

Supplementary Fig. 8. Residues defining the interdomain distance ($D_{cleft}$) in PTDH.

Supplementary Fig. 9. Distributions of RMSD and Opening Angle in PTDH variants.

Supplementary Video 1. Morphing trajectories of TS-PTDH, NRC-02, and NRC-02-ES.

Supplementary Fig. 10. Raw data for KIP biotransformations.

Supplementary Fig. 11. Percent conversion data for KIP biotransformations with no cofactor supplementation.

Supplementary Fig. 12. Full time course of phosphite-dependent resazurin reduction.

Supplementary Fig. 13. Select plasmid maps used in this study.

Supplementary Fig. 14. Library quality assessment by calculating $Q_{pool}$ value.

Supplementary Fig. 15-20. $^{1}H$ NMR of synthesized cofactors.

Supplementary Fig. 21-27. $^{13}C$ NMR of synthesized cofactors.

**B. Supplementary References**

### A. Supplementary Tables, Methods, Figures, and Video

**Supplementary Table 1. Strains and plasmids used in this study.**

| **Strains** | **Description** | **Reference** |
| --- | --- | --- |
| XL1-Blue | Cloning strain | Stratagene |
| BL21 (DE3) | Strain for protein expression | Invitrogen |
| Δ*pncC*Δ*ushA* | Strain with gene deletions (*pncC* and *ushA*) in BW25113[1] | Ping et al. 2026[2] |
| Δ*phoA*Δ*phoB* Δ*ushA*Δ*pncC*Δ*phnI*::*kan* | Strain with gene deletions (*phoA*, *phoB*, *pncC*, *ushA* and *phnI*) in BW25113[1] | This study |
| **Plasmids** | **Description** | **Reference** |
| pQE (“Empty”) | $P_{LlacO1}$, ColE1 *ori*, $Amp^R$, N-terminal 6x His-tag | Li et al. 2013[3] |
| pQE-sfGFP | $P_{LlacO1}$::*Av* superfolder GFP, ColE1 *ori*, $Amp^R$ | This study |
| pQE-TS | $P_{LlacO1}$::*Pst* TS PTDH (thermostable variant), ColE1 *ori*, $Amp^R$ | Zou et al. 2012[4] |
| pQE-LY-7 | $P_{LlacO1}$::*Pst* TS PTDH A155N-E175W-A176G-L208V, ColE1 *ori*, $Amp^R$ | Zhang et al. 2022[5] |
| pQE-LY-13 | $P_{LlacO1}$::*Pst* TS PTDH A155N-E175A-A176F, ColE1 *ori*, $Amp^R$ | Zhang et al. 2022[5] |
| pQE-NRC-01 | $P_{LlacO1}$::*Pst* TS PTDH A155N-E175W-A176G-L208V-G154Q-K177E, ColE1 *ori*, $Amp^R$ | Ping et al. 2026[2] |
| pQE-NRC-02 | $P_{LlacO1}$::*Pst* TS PTDH A155N-E175A-A176F-G154Q-K177E, ColE1 *ori*, $Amp^R$ | Ping et al. 2026[2] |
| pQE-NRC-01-SR | pQE-NRC-01 with introduced silent mutations (P66: CCC->CCG, A159: GCA->GCC) | This study |
| pQE-TS-ES | $P_{LlacO1}$::*Pst* TS PTDH D98E-A155S ColE1 *ori*, $Amp^R$ | This study |
| pQE-LY-7-ES | $P_{LlacO1}$::*Pst* TS PTDH D98E-N155S-E175W-A176G-L208V, ColE1 *ori*, $Amp^R$ | This study |
| pQE-LY-13-ES | $P_{LlacO1}$::*Pst* TS PTDH D98E-N155S-E175A-A176F, ColE1 *ori*, $Amp^R$ | This study |
| pQE-NRC-01-ES | $P_{LlacO1}$::*Pst* TS PTDH D98E-N155S-E175W-A176G-L208V-G154Q-K177E, ColE1 *ori*, $Amp^R$ | This study |
| pQE-NRC-02-ES | $P_{LlacO1}$::*Pst* TS PTDH D98E-N155S-E175A-A176F-G154Q-K177E, ColE1 *ori*, $Amp^R$ | This study |
| pQF-XenA | $P_{LlacO1}$::*Pp*XenA, RSF *ori*, $Spec^R$ | Ping et al. 2026[2] |
| pQF-XenA-LVR-ADH | $P_{LlacO1}$:: *Pp*XenA-*Ca*LVR- *Rs*ADH, RSF *ori*, $Spec^R$ | This study |

**Supplementary Table 2. Apparent kinetic parameters of PTDH mutants with $NAD^+$ and $NADP^+$.**

| Enzyme | Cofactor | $k_{cat}$ ($s^{-1}$) | $K_M$ (mM) | $k_{cat}/K_M$ ($mM^{-1}$ $s^{-1}$) |
| --- | --- | --- | --- | --- |
| TS-PTDH[2] | $NAD^+$ | 1.79 ± 0.17 | 0.07 ± 0.01 | 26.7 ± 5.01 |
| | $NADP^+$ | 1.16 ± 0.04 | 2.40 ± 0.10 | 0.48 ± 0.01 |
| NRC-01[2] | $NAD^+$ | 1.36 ± 0.12 | 5.75 ± 0.37 | 0.24 ± 0.02 |
| | $NADP^+$ | 1.43 ± 0.08 | 15.63 ± 2.48 | 0.09 ± 0.01 |
| NRC-01-ES | $NAD^+$ | 0.65 ± 0.02 | 19.28 ± 0.80 | 0.03 ± 0.01 |
| | $NADP^+$ | 0.65 ± 0.01 | 21.74 ± 0.67 | 0.03 ± 0.01 |
| LY-13[5] | $NAD^+$ | 2.06 ± 0.11 | 0.18 ± 0.03 | 12 ± 2 |
| | $NADP^+$ | 0.96 ± 0.02 | 0.05 ± 0.01 | 20 ± 1 |
| LY-13-ES | $NAD^+$ | 0.61 ± 0.01 | 0.11 ± 0.01 | 5.81 ± 0.08 |
| | $NADP^+$ | 0.35 ± 0.01 | 0.11 ± 0.01 | 3.14 ± 0.04 |
| NRC-02[2] | $NAD^+$ | 2.39 ± 0.12 | 7.40 ± 1.22 | 0.33 ± 0.05 |
| | $NADP^+$ | 1.07 ± 0.04 | 7.16 ± 0.70 | 0.15 ± 0.01 |
| NRC-02-ES | $NAD^+$ | 0.59 ± 0.01 | 10.94 ± 0.47 | 0.05 ± 0.01 |
| | $NADP^+$ | 0.67 ± 0.01 | 19.16 ± 0.96 | 0.03 ± 0.01 |

Reactions were performed at 25 °C in 100 mM MOPS buffer (pH 7.25), 10 mM sodium phosphite, and varied cofactor concentrations. Values for TS-PTDH, NRC-01, LY-13, and NRC-02 are listed from literature for comparison[2,5]. NRC-01: TS-PTDH A155N-E175W-A176G-L208V-G154Q-K177E; NRC-01-ES: TS-PTDH D98E-N155S-E175W-A176G-L208V-G154Q-K177E; LY-13: TS-PTDH A155N-E175A-A176F; LY-13-ES: TS-PTDH D98E-N155S-E175A-A176F; NRC-02: TS-PTDH A155N-E175A-A176F-G154Q-K177E; NRC-02-ES: TS-PTDH D98E-N155S-E175A-A176F-G154Q-K177E. Data were generated from three technical replicates and error is one standard deviation.

**Supplementary Table 3. Apparent kinetic parameters of PTDH mutants with $BNA^+$, $BNA\text{-}OMe^+$ (meta-), and $P3NA\text{-}OMe^+$.**

| Enzyme | Cofactor | $k_{cat}$ ($s^{-1}$) ($\times 10^{-5}$) | $K_M$ (mM) | $k_{cat}/K_M$ ($mM^{-1}\ s^{-1}$) ($\times 10^{-5}$) |
|---|---|---|---|---|
| NRC-01-ES | $BNA^+$ | N.D. | N.D. | 0.80 ± 0.01 |
| | $P3NA\text{-}OMe^+$ | N.D. | N.D. | 0.55 ± 0.02 |
| LY-13 | $BNA^+$ | 28.8 ± 0.84 | 38.97 ± 4.33 | 0.74 ± 0.06 |
| | $BNA\text{-}OMe^+$ (meta-) | N.D. | N.D. | 0.24 ± 0.02 |
| LY-13-ES | $BNA^+$ | 68.3 ± 1.05 | 24.29 ± 1.25 | 2.81 ± 0.11 |
| | $BNA\text{-}OMe^+$ (meta-) | N.D. | N.D. | 1.58 ± 0.02 |
| NRC-02-ES | $BNA^+$ | N.D. | N.D. | 0.82 ± 0.05 |
| | $P3NA\text{-}OMe^+$ | N.D. | N.D. | 1.47 ± 0.17 |

Reactions were performed at 25 °C in 100 mM MOPS buffer (pH 7.25), 10 mM sodium phosphite, and varied cofactor concentrations. NRC-01-ES: TS-PTDH D98E-N155S-E175W-A176G-L208V-G154Q-K177E; LY-13: TS-PTDH A155N-E175A-A176F; LY-13-ES: TS-PTDH D98E-N155S-E175A-A176F; NRC-02-ES: TS-PTDH D98E-N155S-E175A-A176F-G154Q-K177E. Data were generated from three technical replicates and error is one standard deviation. *N.D.: not detectable.

**Supplementary Table 4A. Data processing and refinement statistics for TS and NRC-02.**

| | TS | | NRC-02 |
|---|---|---|---|
| Structure form/ligand | Closed / apo | Closed / NAD | Closed / apo |
| Collection | NSLSII 17-ID-2 | NSLSII 17-ID-2 | NSLSII 19-ID |
| Crystal condition | MCSG1 B1 | MCSG1 B8 | MCSG1 B11 |
| PDB entry ID | 9PR0 | 9PR2 | 9PRV |
| **Data processing**[a] | | | |
| Space group | $P6_422$ | $P6_422$ | $P6_422$ |
| Cell dimensions<br>*a, b, c* (Å),<br>*α, β, γ* (°) | <br>99, 99, 136<br>90, 90, 120 | <br>95, 95, 139<br>90, 90, 120 | <br>94, 94, 141<br>90, 90, 120 |
| Resolution range (Å) | 50 - 2.31<br>(2.35-2.31) | 50 - 2.07<br>(2.11-2.07) | 50 - 1.82<br>(1.85-1.82) |
| Unique reflections | 17,721 (853) | 23,166 (1,131) | 33,281 (1,621) |
| R-merge[b] | 0.44 (1.17) | 0.29 (1.68) | 0.41 (3.08) |
| Mean I/sigma(I) | 10.8 (1.56) | 19.2 (2.06) | 17.1 (1.35) |
| CC1/2[c] | 0.999 (0.50) | 0.997 (0.93) | 0.995 (0.51) |
| Completeness (%) | 99.9 (98.4) | 100 (100) | 100 (100) |
| Redundancy | 33.0 (14.2) | 36.0 (22.0) | 20.3 (12.2) |
| Wilson B-factor ($Å^2$) | 19.6 | 29.2 | 16.6 |
| **Refinement** | | | |
| Resolution range (Å) | 49.3 - 2.31 | 46.4 - 2.08 | 46.9 – 1.82 |
| Reflections work / test | 16,752 / 932 | 21,982 / 1,143 | 31,659 / 1,572 |
| $R_{work}/R_{free}$ | 21.1 / 26.6 | 16.7 / 22.4 | 15.7 / 19.1 |
| RMSD (bonds) (Å) | 0.006 | 0.007 | 0.005 |
| RMSD (angles) (°) | 1.12 | 1.31 | 1.32 |
| **Number of atoms** | | | |
| Protein | 2,541 | 2,582 | 2,599 |
| NAD | - | 44 | - |
| Hetero atoms (not NAD) | 2 | 12 | 3 |

| | | | |
|---|---|---|---|
| Water | 125 | 201 | 384 |
| **B-factors ($Å^2$)** | | | |
| Average B-factor | 35.9 | 34.4 | 25.0 |
| Protein | 36.1 | 34.1 | 23.8 |
| NAD | - | 30.9 | - |
| Hetero atoms (not NAD) | 36.4 | 47.1 | 22.7 |
| Water | 32.2 | 38.2 | 33.0 |
| **MolProbity validation**[d] | | | |
| Ramachandran outliers (%) | 0.00 | 0.00 | 0.00 |
| Ramachandran favored (%) | 96.6 | 97.9 | 97.9 |
| Rotamer outliers (%) | 0.38 | 0.37 | 1.82 |
| MolProbity Clashscore | 2.15 | 1.87 | 2.47 |
| MolProbity score | 1.20 | 0.98 | 1.26 |

[a] Values in parentheses correspond to the highest resolution shell.

[b] R-merge = $\Sigma h \Sigma j |I_{hj} – <I_h>| / \Sigma h \Sigma j I_{hj}$, where $I_{hj}$ is the intensity of observation j of reflection h.

[c] As defined by Karplus and Diederichs[6].

[d] As defined by MolProbity[7].

**Supplementary Table 4B. Data processing and refinement statistics for NRC-02-ES and TS-ES.**

| | NRC-02-ES | TS-ES | |
| --- | --- | --- | --- |
| Structure form/ligand | Closed / apo<br>Open / apo | Closed / apo | Closed / NAD |
| Collection | NSLSII 19-ID | NSLSII 19-ID | SSRL BL9-2 |
| Crystal condition | MCSG1 B3 | MCSG1 B1 | MCSG1 B8 |
| PDB entry ID | 9PU9 | 9PUC | 9PU6 |
| **Data processing**[a] | | | |
| Space group | $P2_12_12_1$ | $P6_422$ | $P6_422$ |
| Cell dimensions<br>$a, b, c$ (Å),<br>$\alpha, \beta, \gamma$ (°) | <br>66, 91, 145<br>90, 90, 90 | <br>95, 95, 139<br>90, 90, 120 | <br>94, 94, 140<br>90, 90, 120 |
| Resolution range (Å) | 50 – 1.44<br>(1.46-1.44) | 50 – 1.93<br>(1.96-1.93) | 50 – 2.03<br>(2.07-2.03) |
| Unique reflections | 157,130 (7,769) | 27,744 (1,296) | 23,957 (1,034) |
| R-merge[b] | 0.15 (1.11) | 0.31 (2.03) | 0.17 (1.06) |
| Mean I/sigma(I) | 21.7 (1.60) | 14.3 (1.13) | 22.2 (1.37) |
| CC1/2[c] | 0.996 (0.51) | 1.00 (0.50) | 0.998 (0.60) |
| Completeness (%) | 100 (99.9) | 99.6 (95.9) | 98.2 (86.5) |
| Redundancy | 9.7 (5.2) | 21.0 (11.6) | 29.9 (10.1) |
| Wilson B-factor ($Å^2$) | 11.4 | 18.4 | 33.3 |
| **Refinement** | | | |
| Resolution range (Å) | 49.92 – 1.44 | 46.9 – 1.93 | 44.8 – 2.03 |
| Reflections work / test | 157,015/8,061 | 26,272 / 1,426 | 22,734 / 1,182 |
| $R_{work}/R_{free}$ | 12.8/16.5 | 17.0 / 21.6 | 17.6 / 21.9 |
| RMSD (bonds) (Å) | 0.014 | 0.009 | 0.008 |
| RMSD (angles) (°) | 1.28 | 1.36 | 1.32 |
| **Number of atoms** | | | |
| Protein | 5,588 | 2,615 | 2,564 |
| NAD | - | - | 44 |

| | | | |
|---|---|---|---|
| Hetero atoms (not NAD) | 6 | 7 | 2 |
| Water | 867 | 276 | 232 |
| **B-factors ($Å^2$)** | | | |
| Average B-factor | 20.6 | 27.9 | 42.1 |
| Protein | 18.2 | 27.0 | 41.8 |
| NAD | - | - | 39.3 |
| Hetero atoms (not NAD) | 19.5 | 71.6 | 47.0 |
| Water | 35.2 | 34.7 | 46.6 |
| **MolProbity validation**[d] | | | |
| Ramachandran outliers (%) | 0.00 | 0.00 | 0.00 |
| Ramachandran favored (%) | 97.6 | 97.9 | 97.0 |
| Rotamer outliers (%) | 1.5 | 1.81 | 1.13 |
| MolProbity Clashscore | 4.17 | 2.44 | 2.48 |
| MolProbity score | 1.42 | 1.26 | 1.25 |

[a] Values in parentheses correspond to the highest resolution shell.

[b] R-merge = $\Sigma h \Sigma j |I_{hj} – <I_h>| / \Sigma h \Sigma j I_{hj}$, where $I_{hj}$ is the intensity of observation j of reflection h.

[c] As defined by Karplus and Diederichs[6].

[d] As defined by MolProbity[7].

#### Supplementary Method 1. Synthesis methods of noncanonical nicotinamide cofactors.

Synthesis methods, $^1H$ NMR, and $^{13}C$ NMR for $BNA^+$, $BNA\text{-}OMe^+$ (para-), $BNA\text{-}CF_3^+$, $P2NA^+$, $P2NA\text{-}OH^+$, $P2NA\text{-}CF_3^+$, and $P3NA^+$ are described by Kenney et al.[8] Synthesis methods and $^1H$ NMR for $BANA^+$ are described in Saleh et al.[9] $^1H$ NMR and $^{13}C$ NMR for $P3NA\text{-}OMe^+$ are also described by Kenney et al.[8], though synthesis methods for $P3NA\text{-}OMe^+$ are described below with an additional note.

***1-(3-methoxy)benzylnicotinamide bromide*** **($BNA\text{-}OMe^+$(meta-))** was chemically synthesized using the general procedure reported in King et al.[10] with the following starting materials: 4.97 mmol (0.607 g) nicotinamide and 4.97 mmol (1.00 g) 3-methoxybenzyl bromide (Sigma-Aldrich). The title compound was obtained as a lustrous fine white powder in a 92% isolated yield (1.48 g, 4.57 mmol). $^1H$ NMR (500 MHz, $D_2O$) δ 9.38 (s, 1H), 9.10 (d, $J$ = 6.2 Hz, 1H), 8.94 (d, $J$ = 8.2 Hz, 1H), 8.23 (dd, $J$ = 7.9, 6.5 Hz, 1H), 7.44 (t, $J$ = 8.1 Hz, 1H), 7.14 – 7.05 (m, 3H), 5.89 (s, 2H), 3.84 (s, 3H); $^{13}C$ NMR (150 MHz, $D_2O$), δ 165.7, 159.7, 146.5, 144.4, 144.3, 134.1, 133.7, 131.1, 128.6, 121.9, 115.7, 114.9, 65.0, 55.6.

***1-(4-methylthio)benzylnicotinamide bromide*** **($BNA\text{-}SMe^+$)** was chemically synthesized using the general procedure reported in King et al.[10] with the following starting materials: 1.38 mmol (0.169 g) nicotinamide and 1.38 mmol (0.300 g) 4-(methylthio)benzyl bromide (Sigma-Aldrich). The title compound was obtained as a pearlescent, flaky white powder in an 89% isolated yield (0.418 g, 1.23 mmol). $^1H$ NMR (400 MHz, $CD_3OD$) δ 9.48 (s, 1H), 9.12 (dt, $J$ = 6.1, 1.3 Hz, 1H), 8.96 (ddd, $J$ = 8.1, 1.7, 1.3 Hz, 1H), 8.20 (dd, $J$ = 7.9, 6.3 Hz, 1H), 7.48 – 7.44 (m, 2H), 7.35 – 7.32 (m, 2H), 5.86 (s, 2H), 2.48 (s, 3H); $^{13}C$ NMR (150 MHz, $CD_3OD$), δ 163.8, 146.1, 144.6, 144.1, 142.1, 134.7, 129.7, 128.8, 128.3, 126.5, 64.5, 13.7.

***1-(4-iodo)benzylnicotinamide bromide*** **($BNA\text{-}I^+$)** was chemically synthesized using the general procedure reported in King et al.[10] with the following starting materials: 3.38 mmol (0.413 g) nicotinamide and 3.38 mmol (1.00 g) 4-iodobenzyl bromide (Sigma-Aldrich). The title compound was obtained as a fine white powder in a 95% isolated yield (1.34 g, 3.20 mmol). $^1H$ NMR (500 MHz, $DMSO\text{-}d_6$) δ 9.73 (s, 1H), 9.38 (d, $J$ = 6.1 Hz, 1H), 9.03 (d, $J$ = 8.2 Hz, 1H), 8.66 (s, 1H), 8.31 (dd, $J$ = 7.9, 6.3 Hz, 1H), 8.20 (s, 1H), 7.82 (d, $J$ = 8.3 Hz, 2H), 7.44 (d, $J$ = 8.3 Hz, 2H), 5.96 (s, 2H); $^{13}C$ NMR (150 MHz, $DMSO\text{-}d_6$), δ 163.2, 146.9, 145.4, 144.4, 138.4, 134.6, 134.0, 131.8, 128.8, 97.1, 63.3.

***1-(4-aminomethyl)benzylnicotinamide bromide*** **($BNA\text{-}CH_2NH_2^+$)** A precursor of 1-(4-aminomethyl)benzylnicotinamide bromide was chemically synthesized using the general procedure reported in King et al.[10] with the following starting materials: 1.65 mmol (0.201 g) nicotinamide and 1.65 mmol (0.495 g) *tert*-butyl 4-(bromomethyl)benzylcarbamate (Sigma-Aldrich). The compound was obtained as a lustrous white powder in an 88% isolated yield (0.612 g, 1.45 mmol). 1-(4-aminomethyl)benzylnicotinamide bromide was chemically synthesized by dissolving 0.47 mmol (0.198 g) precursor in 20 mL 1:1 DCM:TFA in a round bottom flask. The reaction mixture was then stirred for 4 hours at room temperature. The solution was then dried in vacuo. The title compound was obtained as a fine peach-colored powder in an 85% isolated yield (0.129 g, 0.40 mmol). $^1H$ NMR (500 MHz, $D_2O$) δ 9.31 (s, 1H), 9.02 (d, $J$ = 6.2 Hz, 1H), 8.87 (dt, $J$ = 8.2, 1.5 Hz, 1H), 8.15 (dd, $J$ = 8.0, 6.2 Hz, 1H), 7.52 – 7.46 (m, 4H), 5.87 (s, 2H), 4.16 (s, 2H); $^{13}C$ NMR (150 MHz, $D_2O$), δ 165.7, 146.7, 144.5, 134.5, 134.2, 133.1, 130.0, 129.9, 128.7, 64.7, 42.7.

***1-benzyl-3-acetylpyridine chloride* ($BAP^+$)**[11] was a generous gift from Dr. Caroline E. Paul (Delft University of Technology).

***1-benzylnicotinic acid bromide* ($BAA^+$)**[11] was a generous gift from Dr. Caroline E. Paul (Delft University of Technology).

***1-(4-methoxy)phenethylnicotinamide bromide* (P2NA-$OMe^+$)** was chemically synthesized using the general procedure reported in Kenney et al.[8] with the following starting materials: 4.18 mmol (510.47 mg) nicotinamide and 4.18 mmol (900 mg) 4-methyoxyphenethyl bromide (Sigma-Aldrich). The compound was isolated as a white powder in a 40.5% yield (570 mg, 1.69 mmol). $^1H$ NMR (498 MHz, DMSO) δ 9.55 (s, 1H), 9.14 (dt, *J* = 6.2, 1.4 Hz, 1H), 8.96 (dt, *J* = 8.2, 1.5 Hz, 1H), 8.61 (s, 1H), 8.26 (dd, *J* = 8.1, 6.0 Hz, 1H), 8.19 (s, 1H), 7.22 – 7.17 (m, 2H), 6.92 – 6.85 (m, 2H), 4.90 (t, *J* = 7.6 Hz, 2H), 3.74 (s, 3H), 3.26 (t, *J* = 7.6 Hz, 2H).

***1-(3-(4-methoxyphenyl))propylnicotinamide bromide* (P3NA-$OMe^+$)** was chemically synthesized using the general procedure reported in King et al.[10] with the following starting materials: 2.18 mmol (0.267 g) nicotinamide and 2.18 mmol (0.500 g) 1-(3-bromopropyl)-4-methoxybenzene (Ambeed). The title compound was obtained as a flaky white powder in a 32% isolated yield (0.242 g, 0.69 mmol). Note that 1-(3-bromopropyl)-4-methoxybenzene was obtained from Ambeed (Cat. No.: A822151). Starting material purchased from a different vendor (Sigma-Aldrich) yielded a gray-brown, granular product that showed no enzymatic activity. $^1H$ NMR (500 MHz, $D_2O$) δ 9.11 (s, 1H), 8.98 (d, *J* = 6.1 Hz, 1H), 8.80 (d, *J* = 8.5 Hz, 1H), 8.11 (dd, *J* = 7.8, 6.6 Hz, 1H), 7.14 (d, *J* = 8.5 Hz, 2H), 6.85 (d, *J* = 8.4 Hz, 2H), 4.79 (t, *J* = 6.5 Hz, 2H), 3.82 (s, 3H), 2.85 (t, *J* = 6.9 Hz, 2H), 2.54 – 2.48 (m, 2H); $^{13}C$ NMR (150 MHz, $D_2O$), δ 165.3, 157.2, 146.4, 144.4, 143.7, 133.2, 132.6, 129.5, 128.3, 114.3, 62.6, 55.3, 31.2, 30.5.

***1-methylnicotinamide iodide* ($MNA^+$)** was chemically synthesized as described by Slyusarenko et al.[12] and reported in King et al.[10] Methyl iodide was obtained from Sigma-Aldrich. The $^{13}C$ spectra was recorded as follows: $^{13}C$ NMR (150 MHz, $D_2O$), δ 165.9, 147.6, 145.4, 143.9, 133.7, 128.4, 49.1.

***1-butylnicotinamide bromide* ($BuNA^+$)** was chemically synthesized as described by Voltrova et al.[13] and reported in King et al.[10] Butyl bromide was obtained from Sigma-Aldrich. The $^{13}C$ spectra was recorded as follows: $^{13}C$ NMR (150 MHz, $D_2O$), δ 166.0, 146.6, 144.4, 144.0, 134.0, 128.5, 62.5, 32.7, 18.9, 12.8.

***1-(2-carbamoylmethyl)-nicotinamide chloride* ($AmNA^+$)** was chemically synthesized as described by Guarneri et al.[14] with the modifications reported by King et al.[10] 2-chloroacetamide was obtained from Sigma-Aldrich. The $^{13}C$ spectra was recorded as follows: $^{13}C$ NMR (150 MHz, $D_2O$), δ 167.9, 165.7, 148.1, 146.0, 145.1, 133.8, 128.2, 61.9.

***1-(2-carbamoylethyl)-nicotinamide chloride* ($mCH_2Am^+$)**[15] was a generous gift from Dr. Caroline E. Paul (Delft University of Technology).

***1-(3-(4-methoxyphenyl)propyl)-1,4-dihydronicotinamide* (P3NAH-OMe)** was synthesized according to Kenney et al[8] with the modification of using ethyl acetate instead of DCM to extract the cofactor. $^1H$ NMR (498 MHz, DMSO-d6) δ 7.18 – 7.11 (m, 2H), 6.91 – 6.83 (m, 3H), 6.54 (s, 1H), 5.89 (dd, J = 8.0, 1.9 Hz, 1H), 4.61 (dt, J = 7.6, 3.3 Hz, 1H), 3.74 (s, 3H), 3.11 (t, J = 7.1 Hz, 2H), 2.99 (t, J = 2.2 Hz, 2H), 2.55 – 2.48 (m, 2H), 1.75 (p, J = 7.2 Hz, 2H).

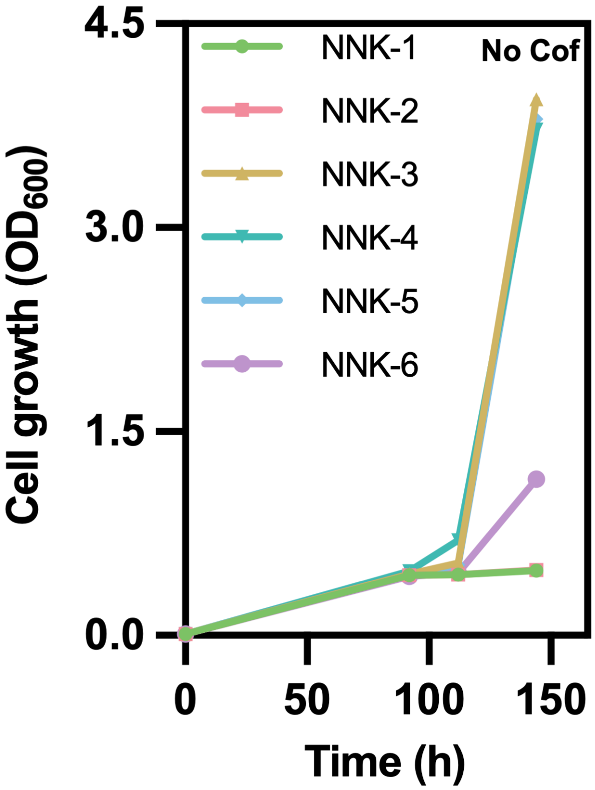


**Supplementary Fig. 1. Cell growth of NNK library cultures in growth selection with no cofactor supplemented.** Though cultures NNK-3, NNK-4, and NNK-5 rescue growth by 144 hours, cultures NNK-1, NNK-2, and NNK-6 do not show the same degree of growth rescue.

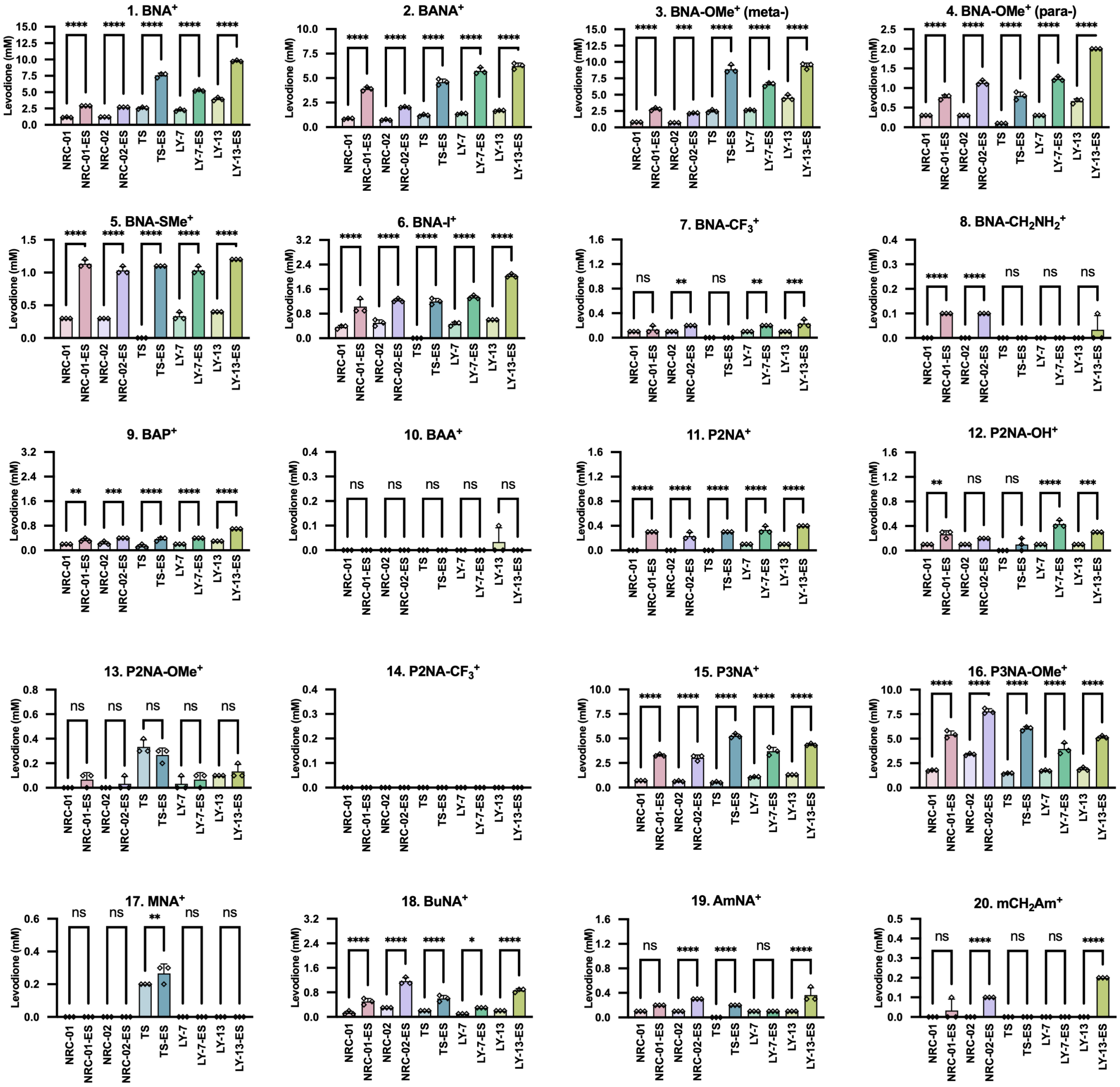



**Supplementary Fig. 2. Activity of PTDH variants with simple synthetic NRCs.** Data is shown in heatmap form in Fig. 2. Reactions were carried out for 74 hours, containing 10 mM KIP, 100 mM phosphite, 10 μM *Ts*OYE, 30-50 μM PTDH, 20 mM cofactor, and 12% DMSO. ES mutations improve activity for varied cofactors on different PTDH scaffolds. Data were generated from three technical replicates (white diamonds) and error bars represent one standard deviation. For each cofactor tested, ordinary one-way ANOVA (assuming equal variances and normal distribution) and Tukey’s test (providing multiplicity adjusted P-values) were conducted using GraphPad Prism 11.0.0. ns: not significant. *: $P \leq 0.05$. **: $P \leq 0.01$. ***: $P \leq 0.001$. ****: $P \leq 0.0001$. Source Data are also provided, including P-values, for the reader's further analysis.

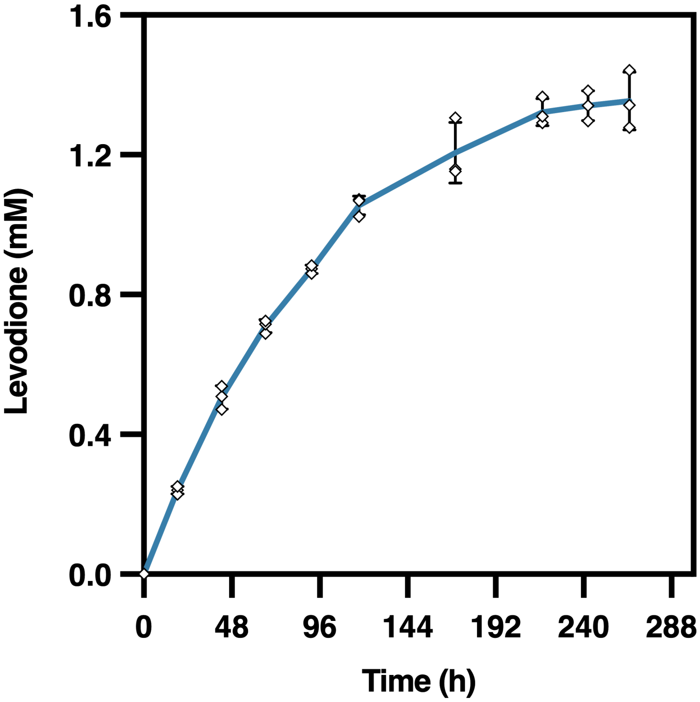


**Supplementary Fig. 3. Total turnover number (TTN) measurement of LY-13-ES with $BNA^+$.** LY-13-ES exhibits a total turnover number of 1354 with $BNA^+$ and remained active for 11 days. This is comparable to another NRC cycling enzyme, *Saccharolobus solfataricus* glucose dehydrogenase (SsGDH) I192T/V306I (TTN: 1183)[16]. 1 μM LY-13-ES was incubated with 100 mM MOPS pH 7.6, 50 mM KIP, 20 μM *Ts*OYE, 100 mM phosphite and 75 mM $BNA^+$ at 30°C with shaking at 250 rpm. Data were generated from three technical replicates (white diamonds) and error bars represent one standard deviation.

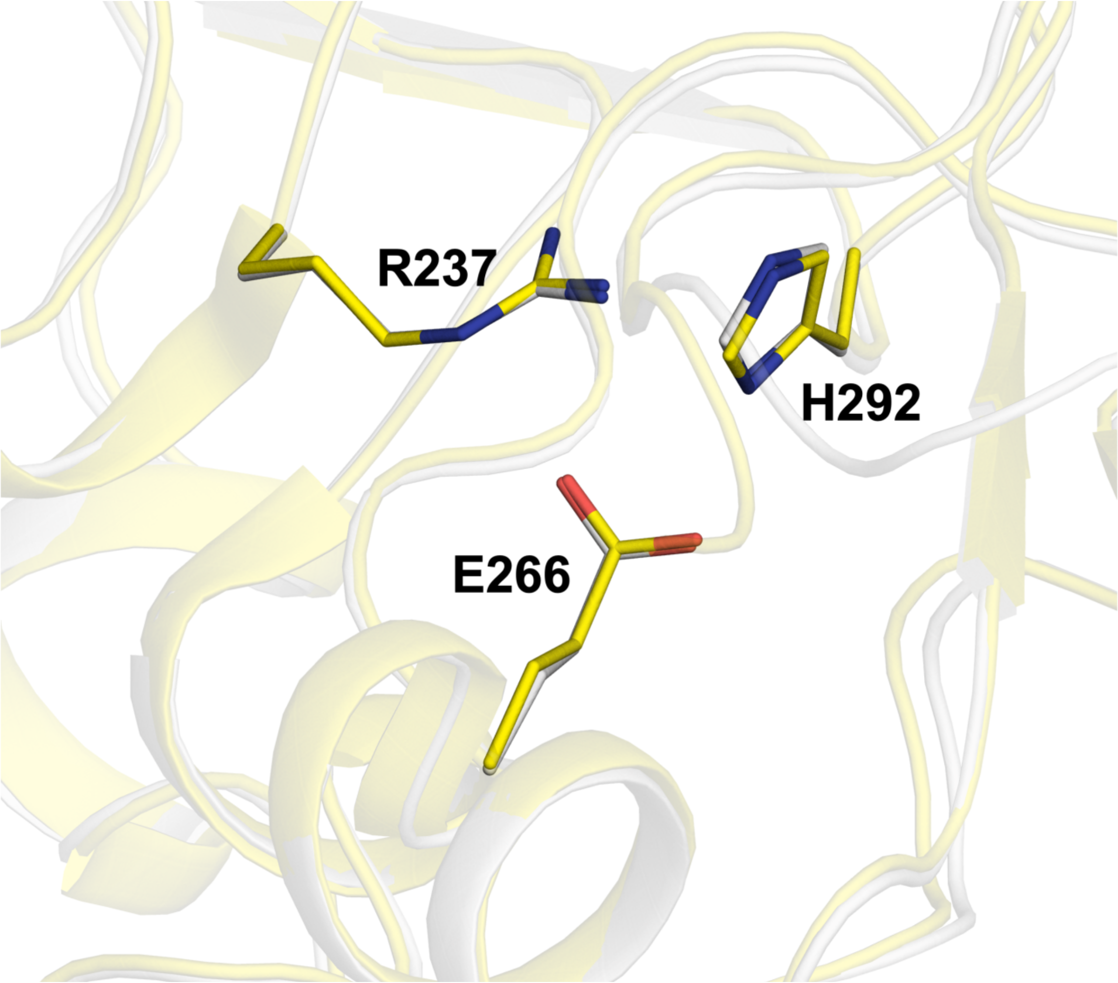


**Supplementary Fig. 4. Catalytic triad residues of TS-PTDH and NRC-02-ES.** Two monomers are superimposed: in white, closed, apo NRC-02-ES (PDB: 9PU9, chain A); in yellow, closed, TS-PTDH crystal with $NAD^+$ bound (PDB: 9PR2)**.** The catalytic triad residues on NRC-02-ES are in the same positions as those on the parent TS-PTDH, indicating that the NRC-02-ES mutations likely do not directly interfere with catalysis.

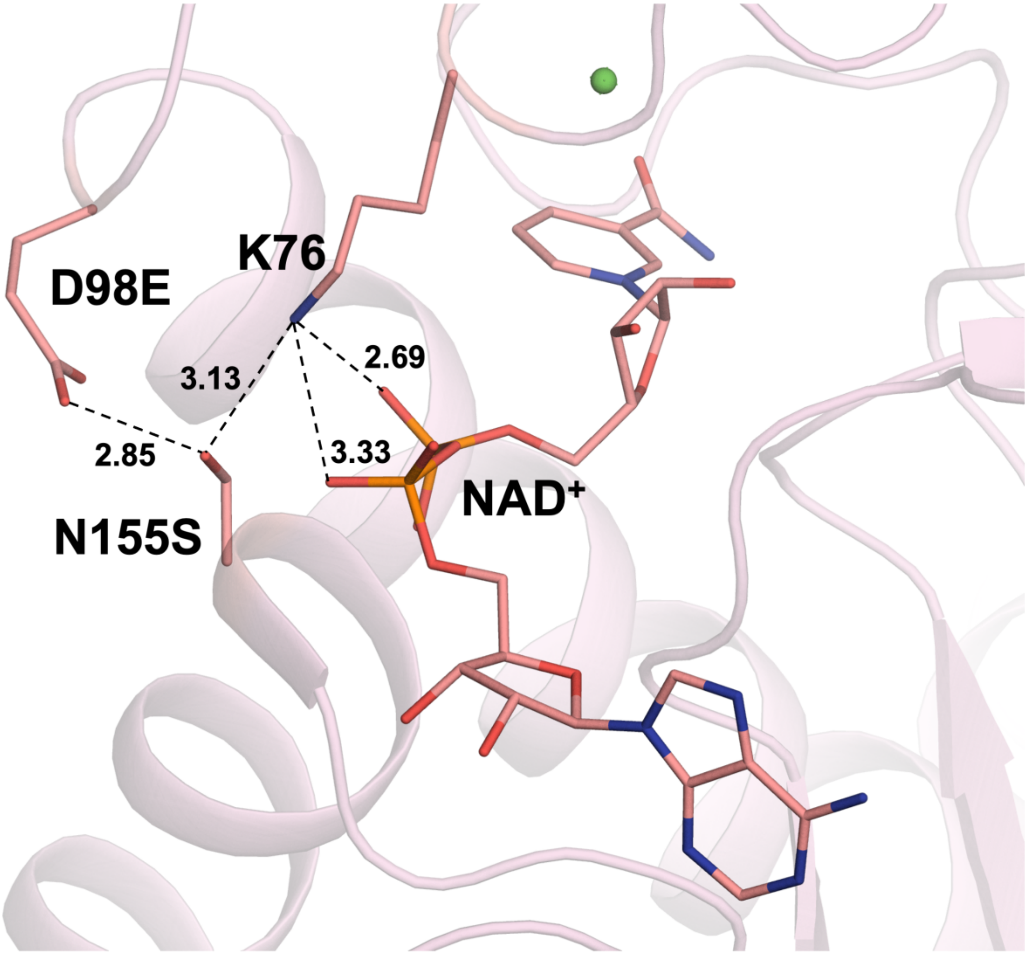


**Supplementary Fig. 5. TS-ES structure with $NAD^+$ bound.** Structure is from PDB ID: 9PU6. The distances are shown in Å. The conformation-modulating K76 can simultaneously hydrogen bond with both N155S and the $NAD^+$ pyrophosphate. ES mutations may lead to over-sampling of the closed state, which might hinder cofactor release and lower turnover.

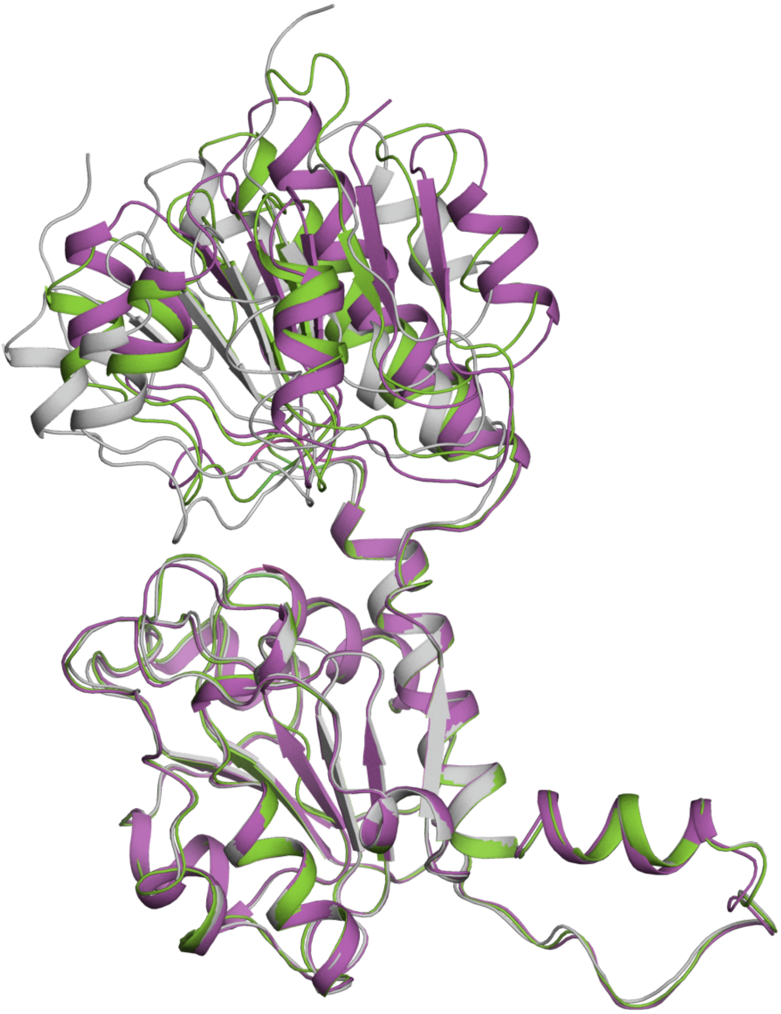

**Supplementary Fig. 6. Global view of open and closed NRC-02-ES monomers.** Both closed and open states are still accessible with ES mutations. Three monomers are superimposed: in purple, open, TS-PTDH apo (PDB: 4EBF, chain E[4]); in gray, closed, apo NRC-02-ES (PDB: 9PU9, chain A); in green, open, apo NRC-02-ES (PDB: 9PU9, chain B). Due to its different conformational state, the closed NRC-02-ES chain (gray) is offset from the open TS-PTDH (purple) and NRC-02-ES chains (green). ES mutations may increase the tendency of sampling the closed state without permanently locking the enzyme in the closed state. A balance between open and closed states is likely desired, as product and cofactor release may be easier in the open state.

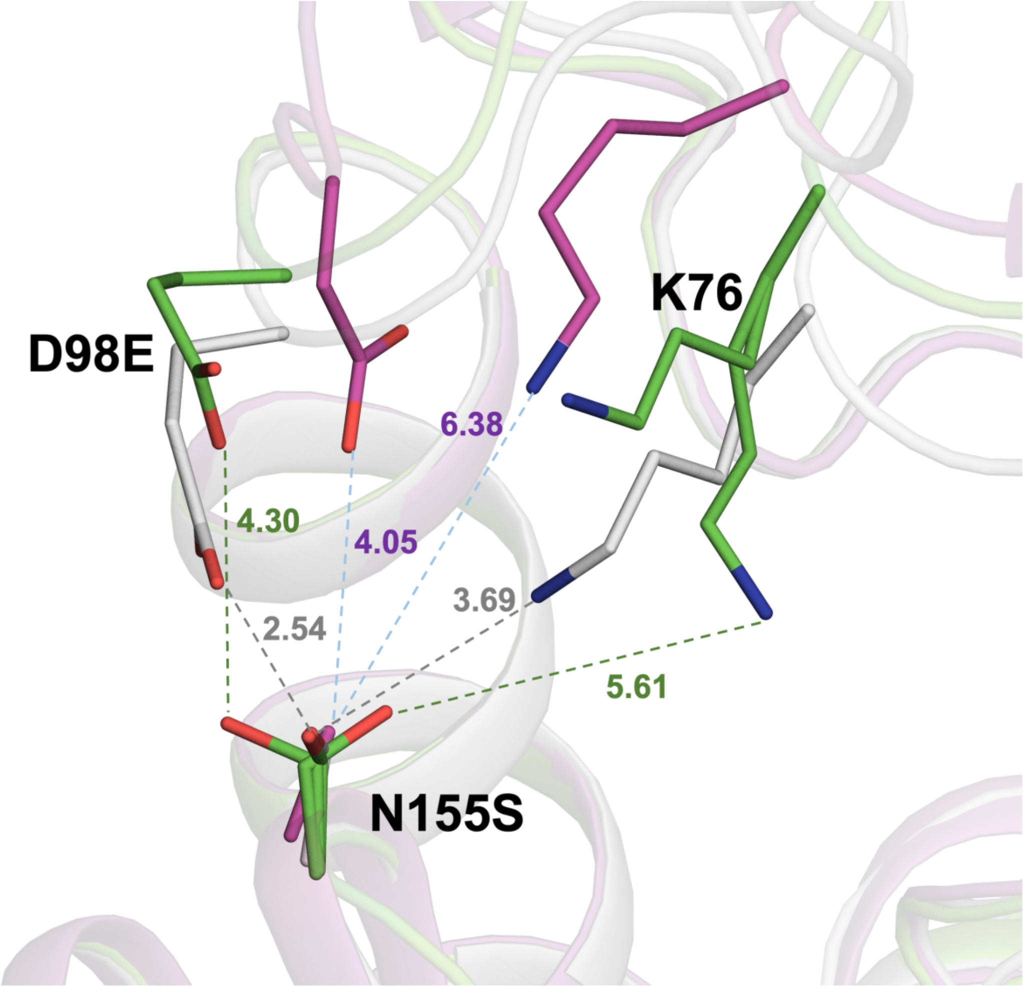


**Supplementary Fig. 7. Close-up view of open and closed NRC-02-ES monomers.** Both open and closed states are accessible with ES mutations, and hydrogen-bonding triad residues are far apart in the open state. Three monomers are superimposed: in purple, open, TS-PTDH apo chain (PDB: 4EBF, chain E[4]); in gray, closed, apo NRC-02-ES (PDB: 9PU9, chain A); in green, open, apo NRC-02-ES (PDB: 9PU9, chain B). Residue names are shown for closed-form apo NRC-02-ES. The distances are shown in Å. In the open NRC-02-ES chain (green), the residues of the hydrogen-bonding triad are far apart and pointed away from each other, compared to the closed NRC-02-ES chain (gray); furthermore, the loop with K76 shifts away in the open state, predicted to not hinder cofactor release. The TS-PTDH chain without ES mutations (purple) shows a possible native position of K76 in the open state. The triad residues in closed NRC-02-ES (gray) are closer together than those of the TS-PTDH chain without ES mutations (purple), showing that the hydrogen-bonding triad is not present in the parent TS-PTDH enzyme.

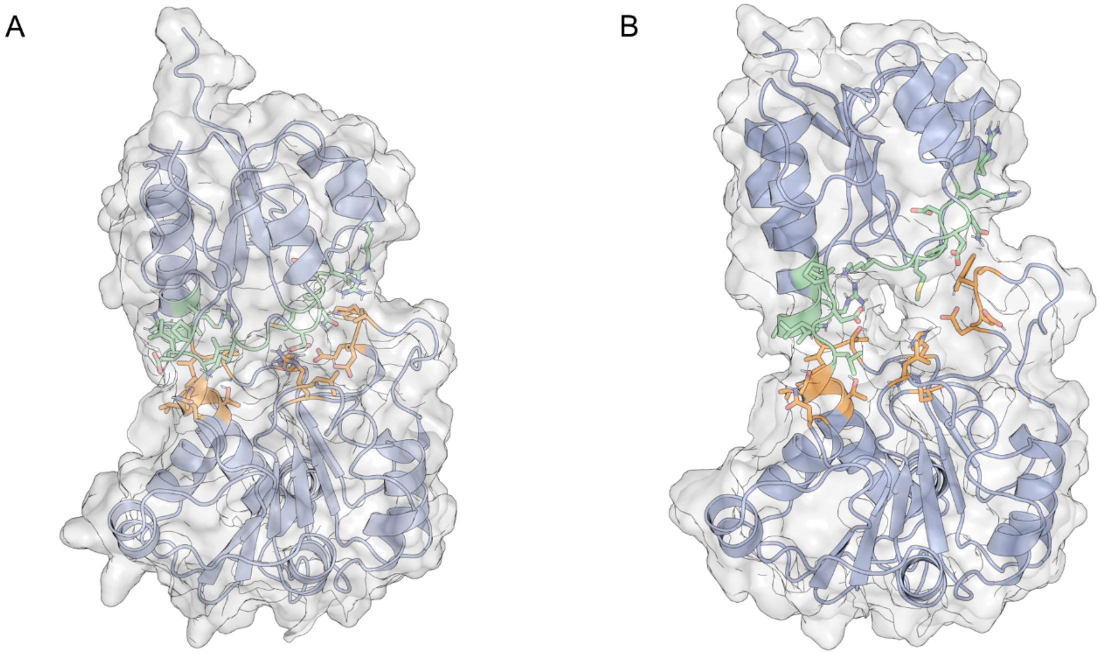


**Supplementary Fig. 8. Residues defining the interdomain distance ($D_{cleft}$) in PTDH.** Front-view structural representation of NRC-02 highlighting the residue sets used to calculate the interdomain distance ($D_{cleft}$) shown as sticks. Residues in the substrate binding domain highlighted in green are as follows: R36, M53, P54, D55, R56, K76, G77, D79, N80, P97, D98, L99, L100, R298, A299, V300, R301, I304. Residues in the cofactor binding domain highlighted in orange are as follows: T101, V102, P103, T104, N155, L210, R237, E266, D267, W268, A269, H292, G294, S295, A296, V297. A) Closed state. B) Open state, showing the residues moving away from each other as the domains move further apart.

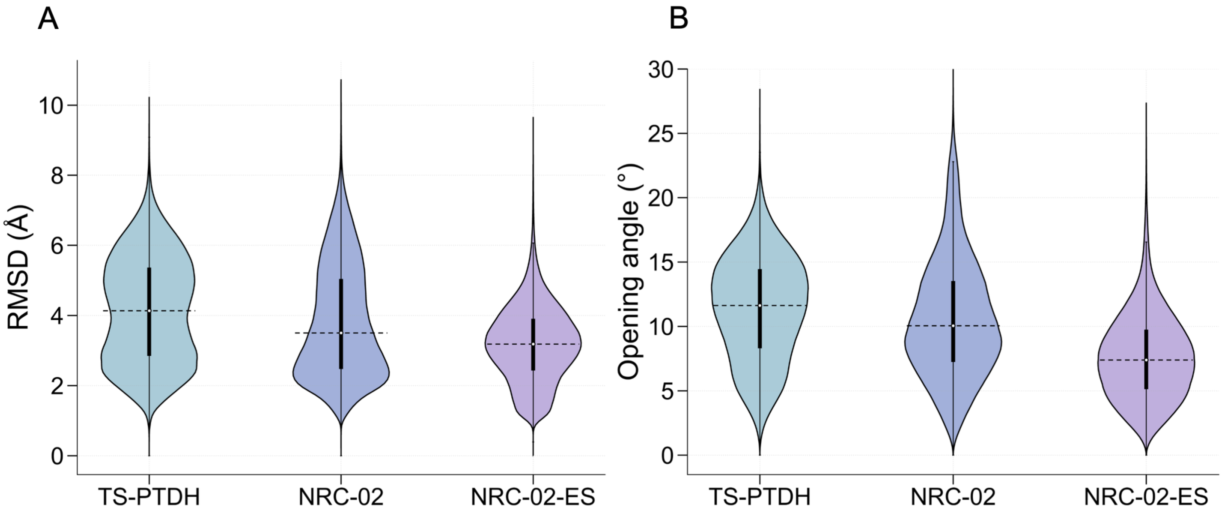


**Supplementary Fig. 9. Distributions of RMSD and Opening Angle in PTDH variants.** Violin plot of RMSD and Opening angle values of TS-PTDH, NRC-02, and NRC-02-ES across all simulation replicates. Distributions show progressive narrowing and left-shifting from TS-PTDH to NRC-02-ES, consistent with increasing stabilization of closed-like conformations in NRC-02-ES.

**Supplementary Video 1.** The morphing trajectories of TS-PTDH, NRC-02, and NRC-02-ES illustrate the conformational transition from a closed to an open state. NRC-02-ES exhibits a markedly smaller hinge angle change relative to TS-PTDH and NRC-02, consistent with its $D_{cleft}$ and RMSD distributions.

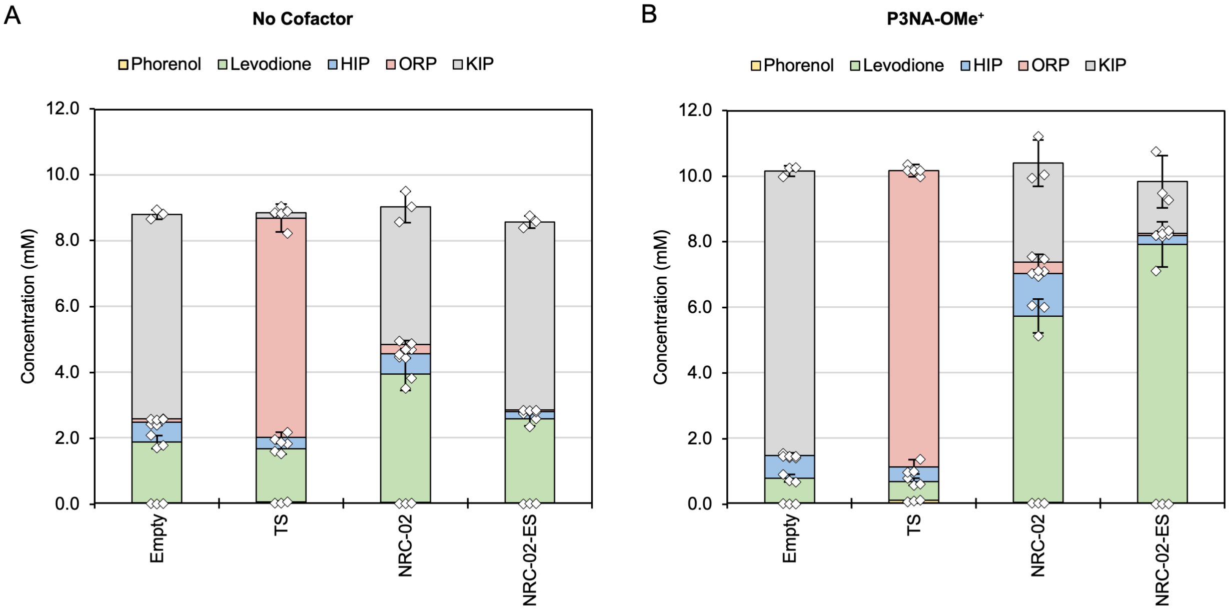


**Supplementary Fig. 10. Raw data for KIP biotransformations.** This data corresponds to the data shown in Fig. 5A and Supplementary Fig. 11. Reactions contained 200 mM phosphite, 200 mM NaCl, 10 mM KIP, 60 mM P3NA-OMe$^+$, 10% DMSO, and cells added to a final $OD_{600}$ of 60. Resting cell reactions were run for 268 hours. A) Resting cell reactions with no cofactor added. Levodione conversion is limited without specific electron delivery via P3NA-OMe$^+$. B) Resting cell reactions with P3NA-OMe$^+$ added. NRC-02-ES, which has diminished $NAD(P)^+$ activity and high activity with P3NA-OMe$^+$, can deliver reducing power specifically to levodione. Data were generated from three biological replicates (white diamonds) and error bars represent one standard deviation.

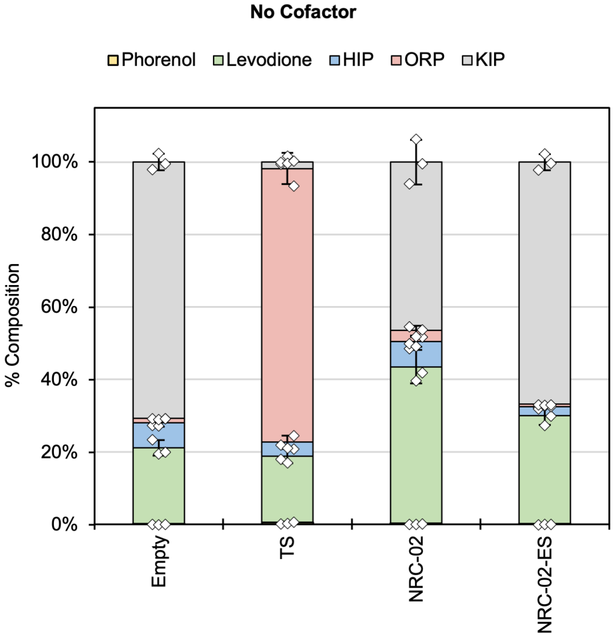


**Supplementary Fig. 11. Percent conversion data for KIP biotransformations with no cofactor supplementation.** Levodione conversion is limited without specific electron delivery via $P3NA\text{-}OMe^{+}$. Data were generated from three biological replicates (white diamonds) and error bars represent one standard deviation.

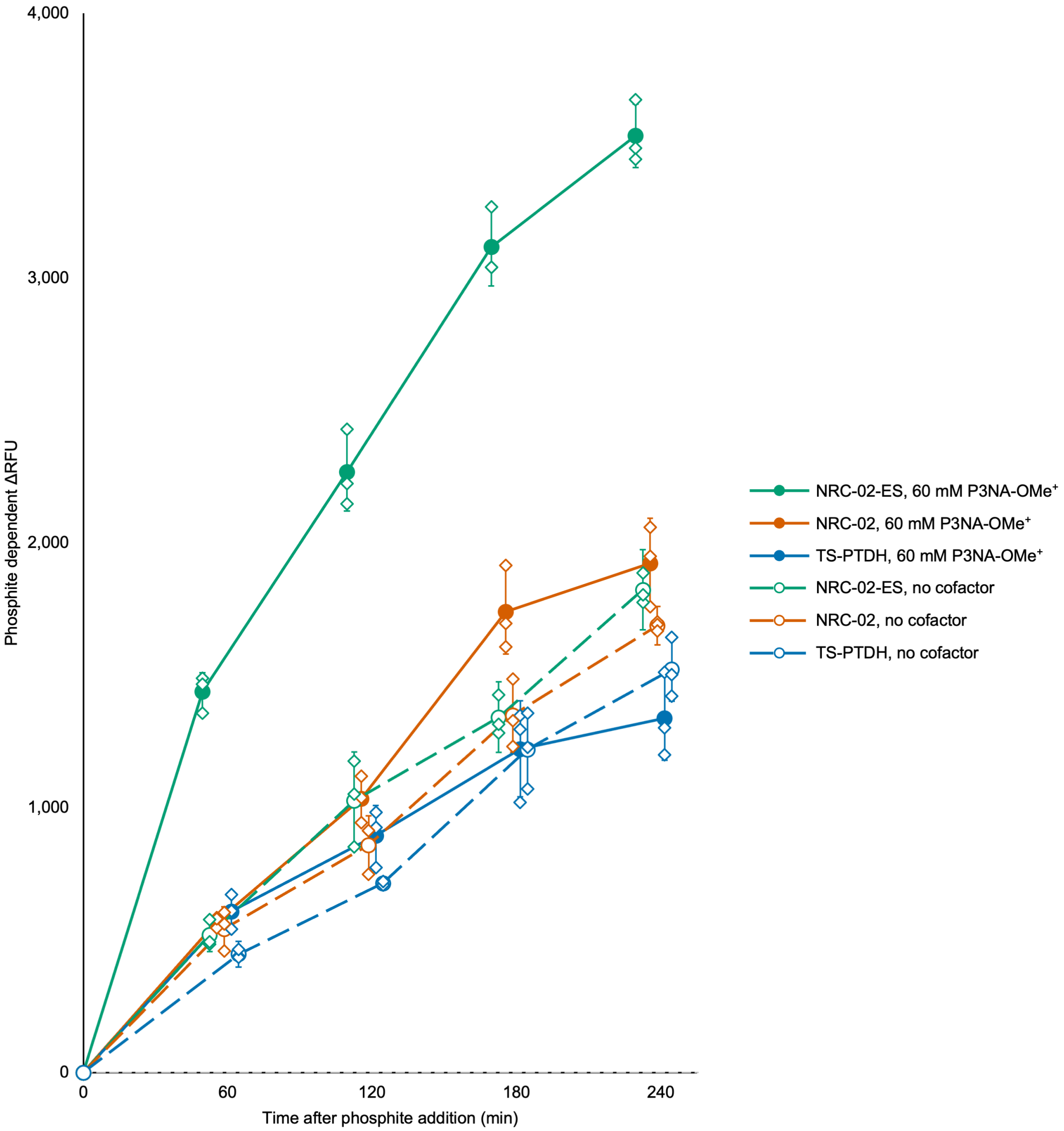


**Supplementary Fig. 12. Full time course of phosphite-dependent resazurin reduction.** Resting *E. coli* BW25113 Δ*pncC*Δ*ushA* expressing NRC-02-ES, NRC-02, and TS-PTDH with (filled, solid) and without (open, dashed) 60 mM P3NA-$OMe^+$. No-phosphite controls were subtracted from each condition to report phosphite-dependent signal. Cells at $OD_{600}$ 5.0, 12.5% DMSO, 3.125 µg/mL polymyxin B, 37 °C; samples diluted 1:40 in M9 wash buffer before reading (Ex 560 / Em 590). Points are n = 3 technical replicates, indicated as white diamonds; error bars are propagated ±1 standard deviation.

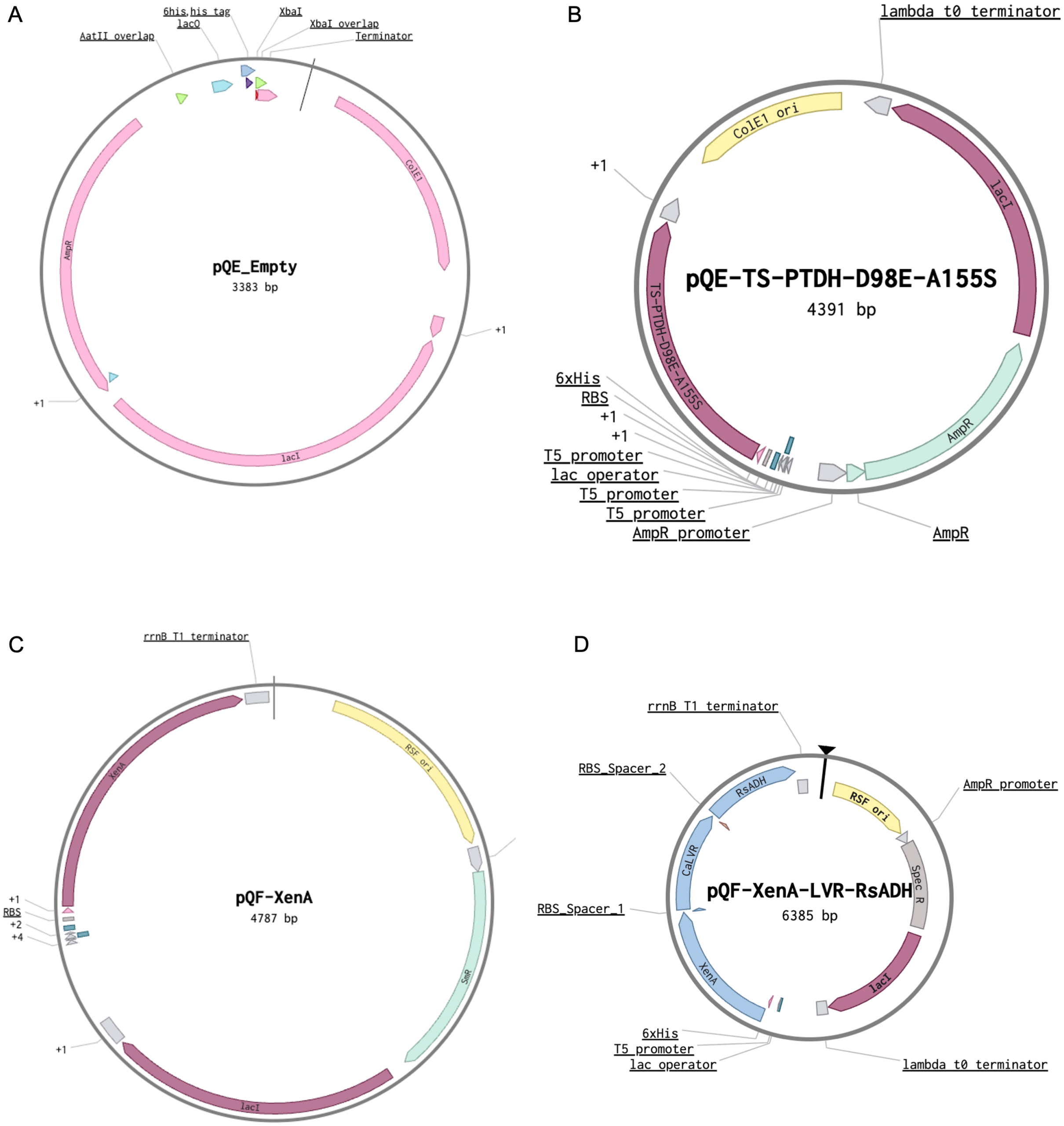



**Supplementary Fig. 13. Select plasmid maps used in this study.** More details are available in Supplementary Table 1. A) pQE_Empty. B) pQE-TS-PTDH-D98E-A155S (pQE-TS-ES). All other pQE plasmids listed in Supplementary Table 1 have a similar plasmid map, but replace the TS-PTDH-D98E-A155S gene with the appropriate gene. C) pQF-XenA. D) pQF -XenA-LVR-ADH.

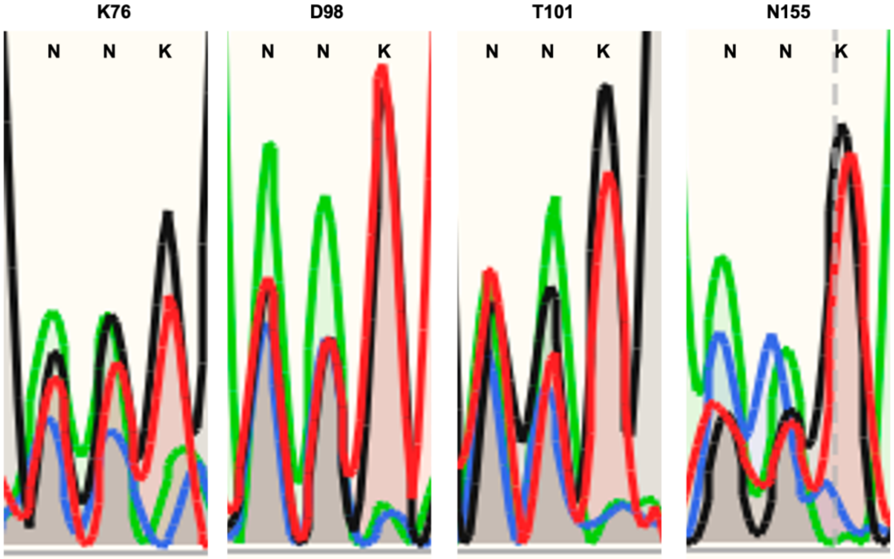


| | K76 N | K76 N | K76 K | D98 N | D98 N | D98 K | T101 N | T101 N | T101 K | N155 N | N155 N | N155 K |
|---|---|---|---|---|---|---|---|---|---|---|---|---|
| A | 0.327 | 0.305 | 0.131 | 0.346 | 0.356 | 0.042 | 0.275 | 0.365 | 0.051 | 0.368 | 0.289 | 0.000 |
| T | 0.228 | 0.237 | 0.327 | 0.230 | 0.214 | 0.461 | 0.275 | 0.197 | 0.400 | 0.187 | 0.189 | 0.446 |
| C | 0.178 | 0.151 | 0.106 | 0.192 | 0.214 | 0.034 | 0.195 | 0.169 | 0.051 | 0.274 | 0.317 | 0.079 |
| G | 0.265 | 0.305 | 0.435 | 0.230 | 0.214 | 0.461 | 0.254 | 0.267 | 0.497 | 0.169 | 0.204 | 0.474 |
| ∑dev | 0.813 | 0.778 | 1.000 | 0.806 | 0.787 | 1.000 | 0.889 | 0.734 | 1.000 | 0.714 | 0.787 | 1.000 |
| $Q_{pool}$ | 0.883 | | | 0.884 | | | 0.892 | | | 0.857 | | |

**Supplementary Fig. 14. Library quality assessment by calculating $Q_{pool}$ value.** $Q_{pool}$ values were calculated from fluorescence sequencing data, indicating diversity of targeted codon. The heights of each peak were measured to calculate the fractional compositions of each base. These values were subtracted from the theoretical composition to get the deviations. Then these absolute values of deviations were subtracted from theoretical composition. ∑dev was the sum of the resulted values. Then $Q_{pool}$ was calculated from ∑dev. Qpool values greater than 0.7 indicate a library with suitable quality[17].

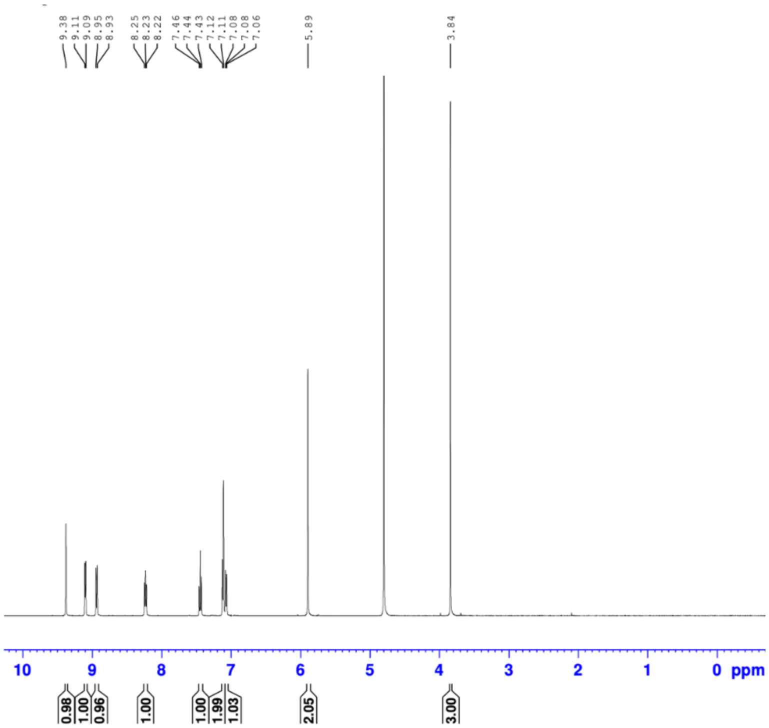


**Supplementary Fig. 15. $^1H$ NMR of BNA-$OMe^+$ (meta-).**

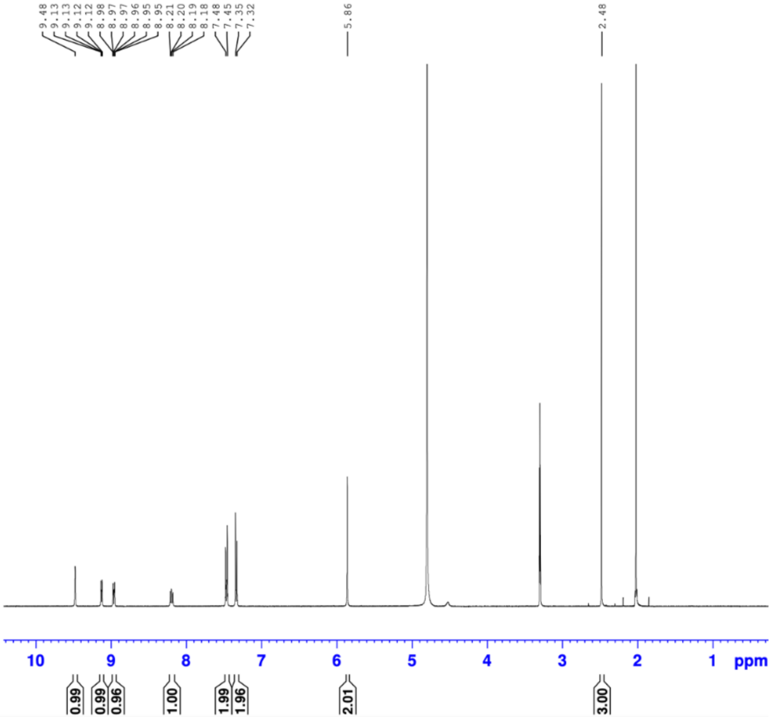


**Supplementary Fig. 16. $^1H$ NMR of BNA-$SMe^+$.**

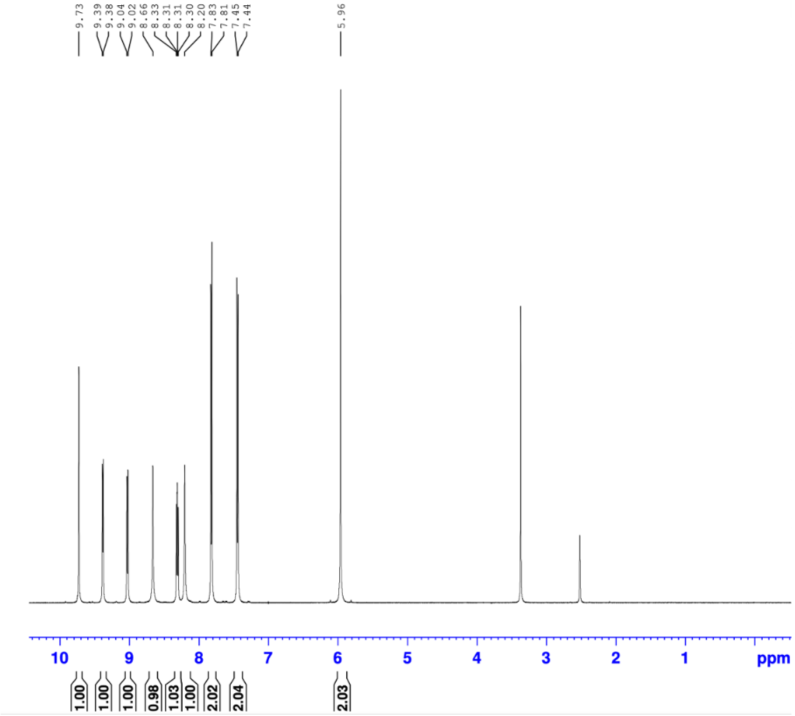


**Supplementary Fig. 17. $^1H$ NMR of BNA-$I^+$.**

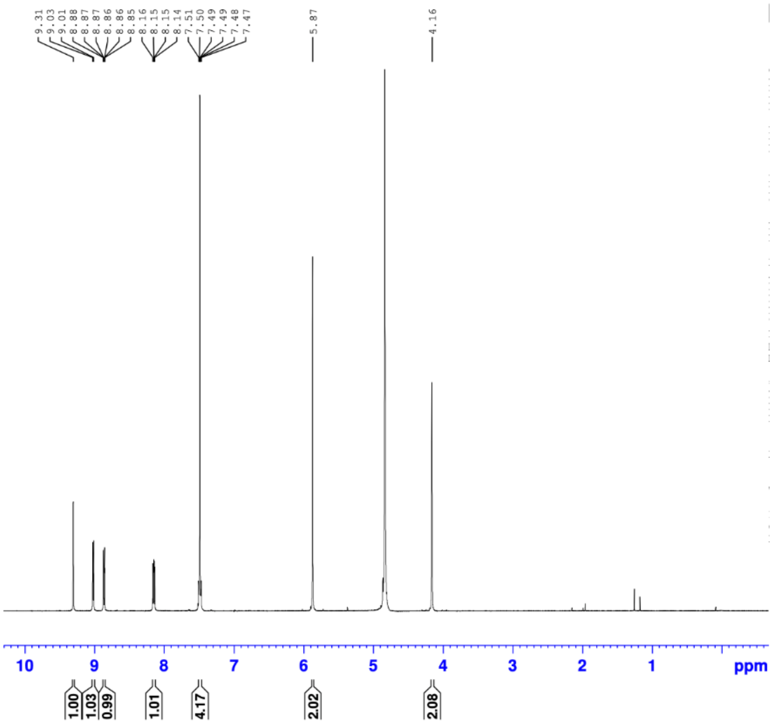


**Supplementary Fig. 18. $^1H$ NMR of BNA-$CH_2NH_2^+$.**

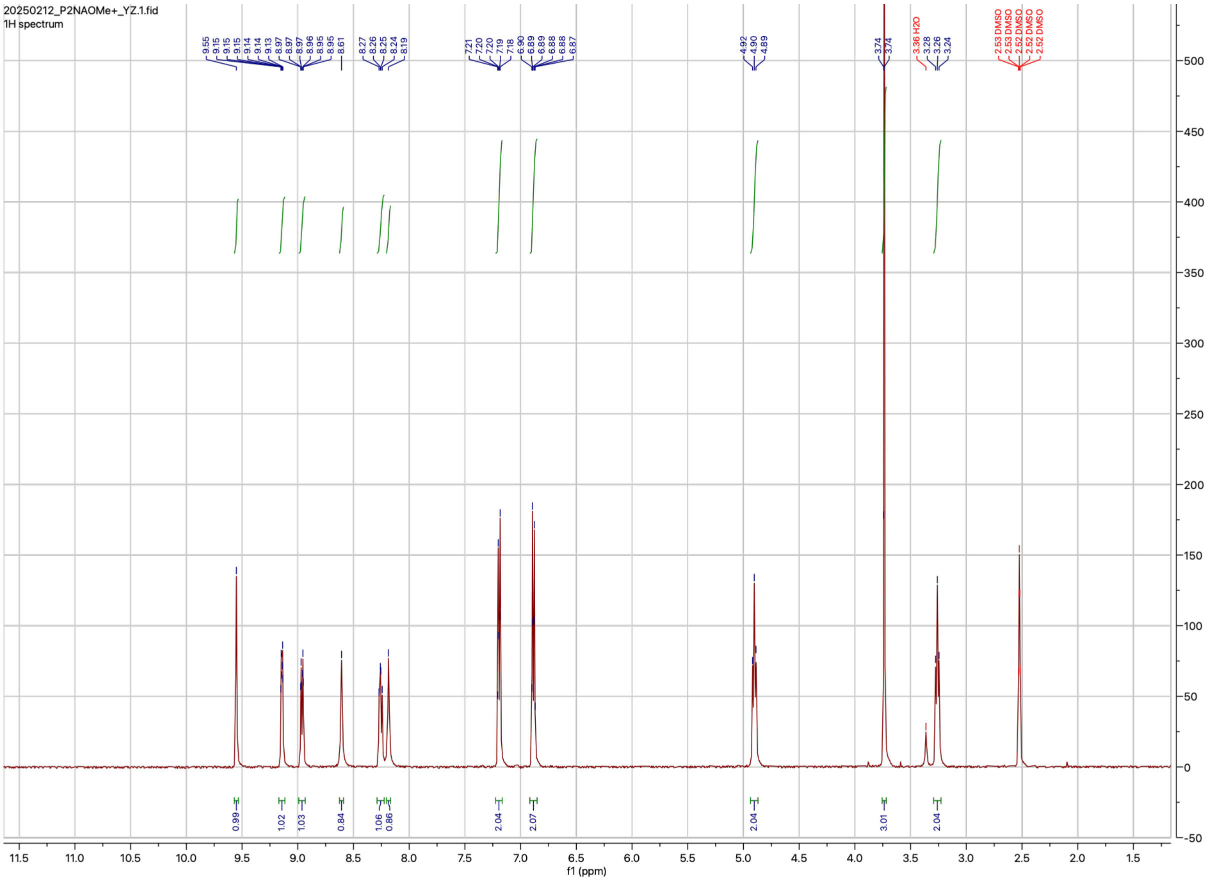



**Supplementary Fig. 19. $^1H$ NMR of P2NA-$OMe^+$.**

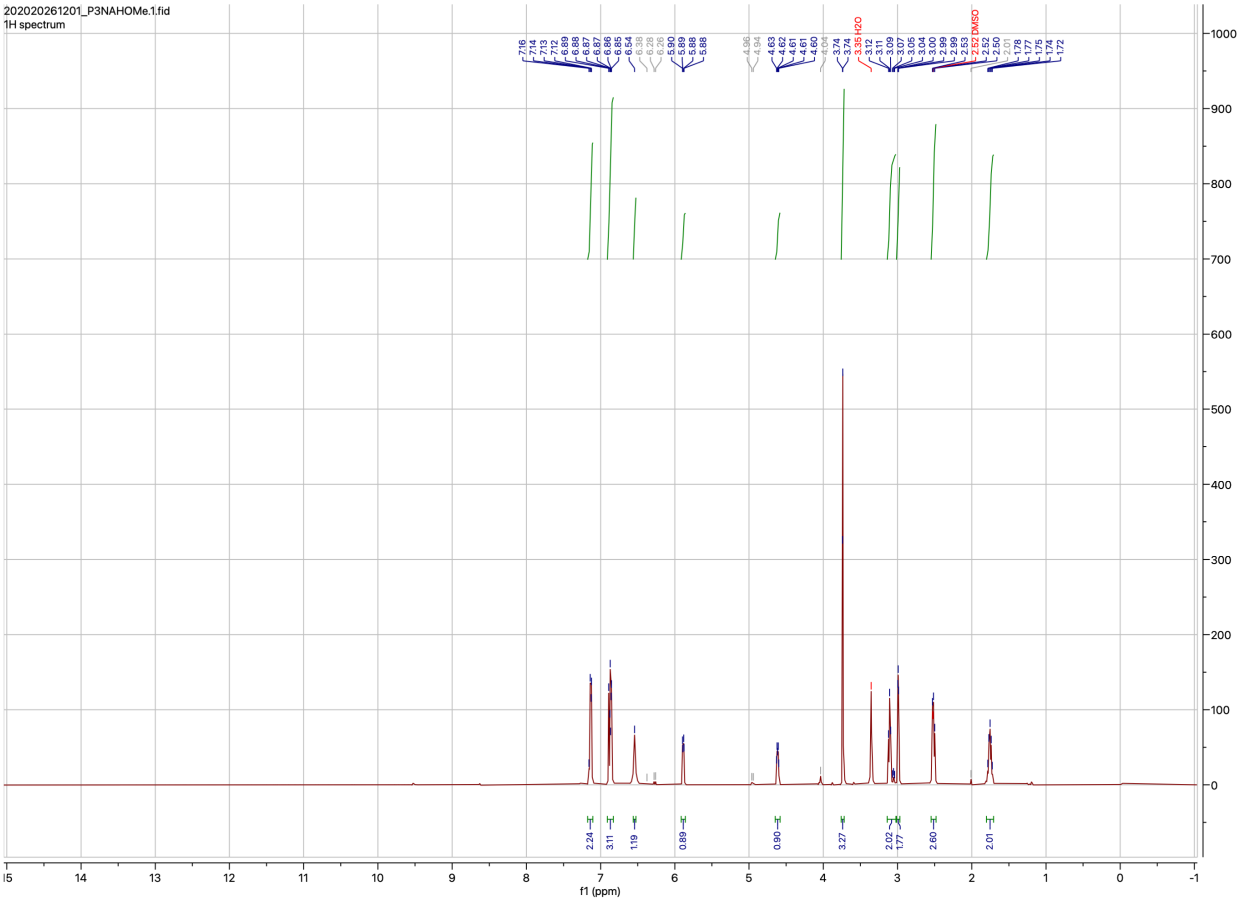


**Supplementary Fig. 20. $^1H$ NMR of P3NAH-OMe.**

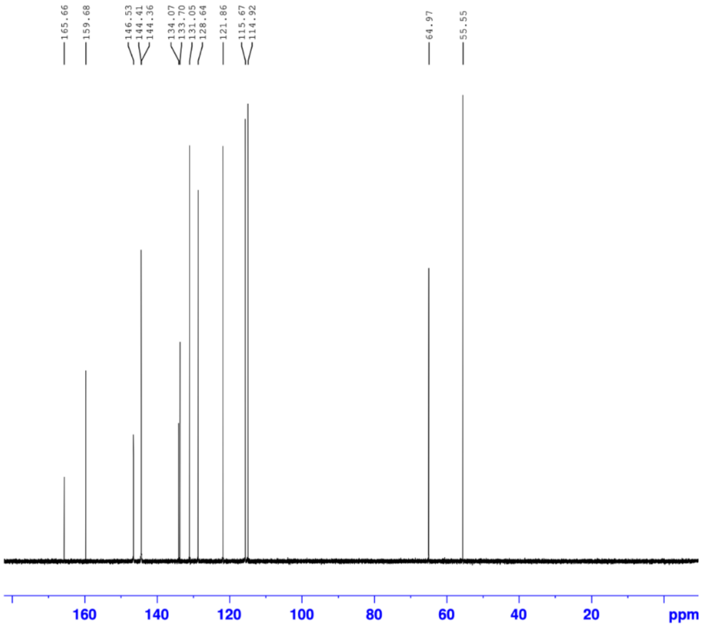


**Supplementary Fig. 21. $^{13}C$ NMR of BNA-$OMe^{+}$ (meta-).**

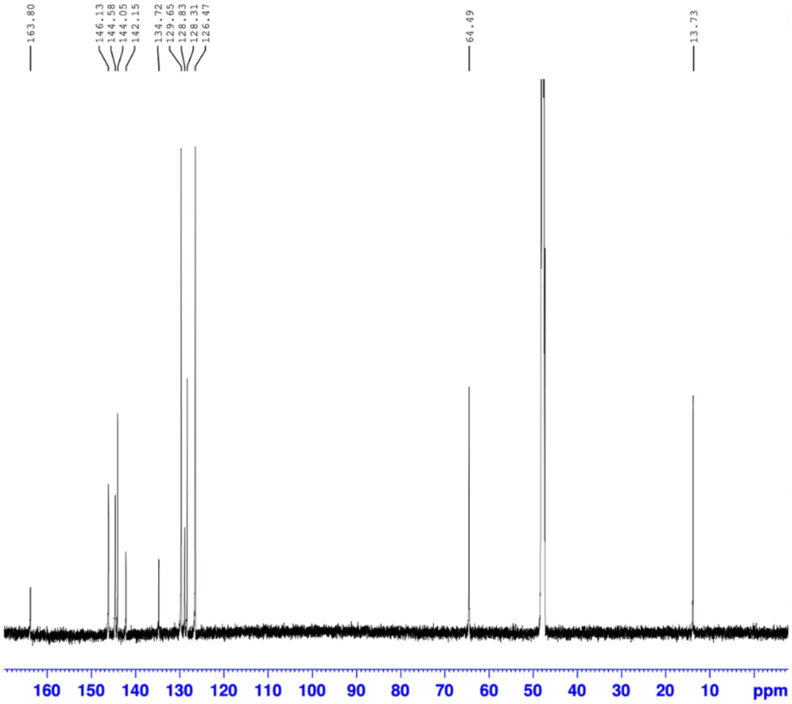


**Supplementary Fig. 22. $^{13}C$ NMR of BNA-$SMe^{+}$.**

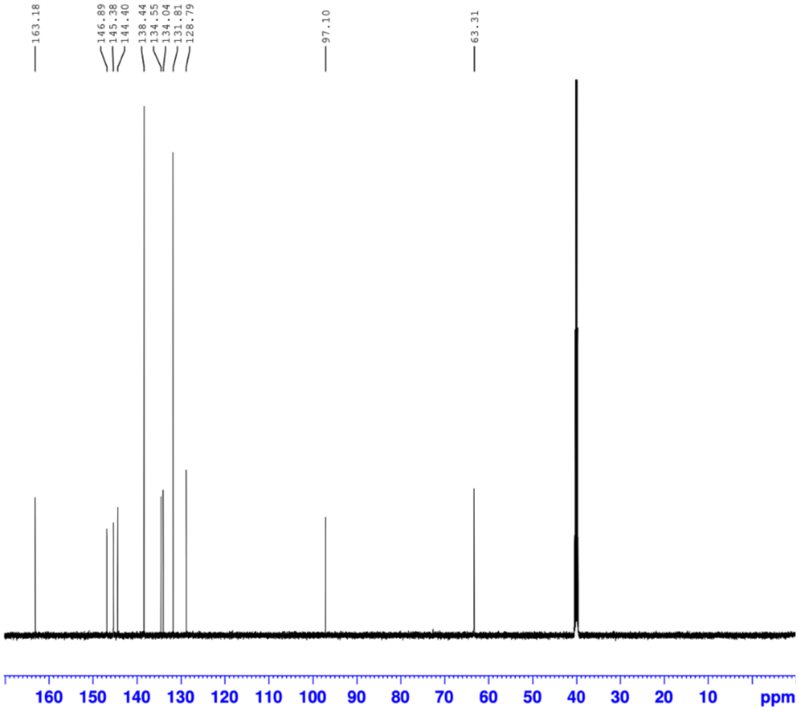


**Supplementary Fig. 23. $^{13}C$ NMR of BNA-$I^+$.**

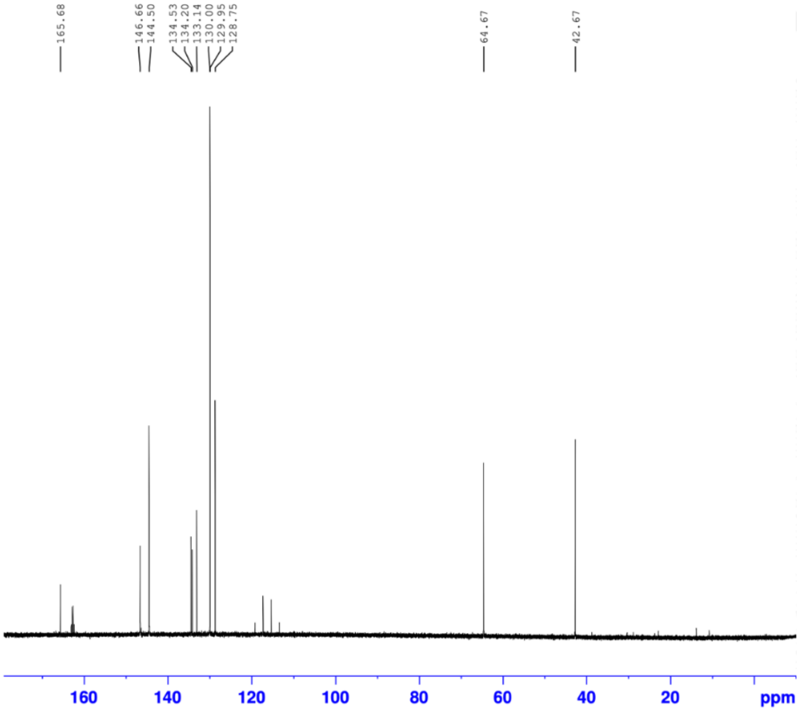


**Supplementary Fig. 24. $^{13}C$ NMR of BNA-$CH_2NH_2^+$.**

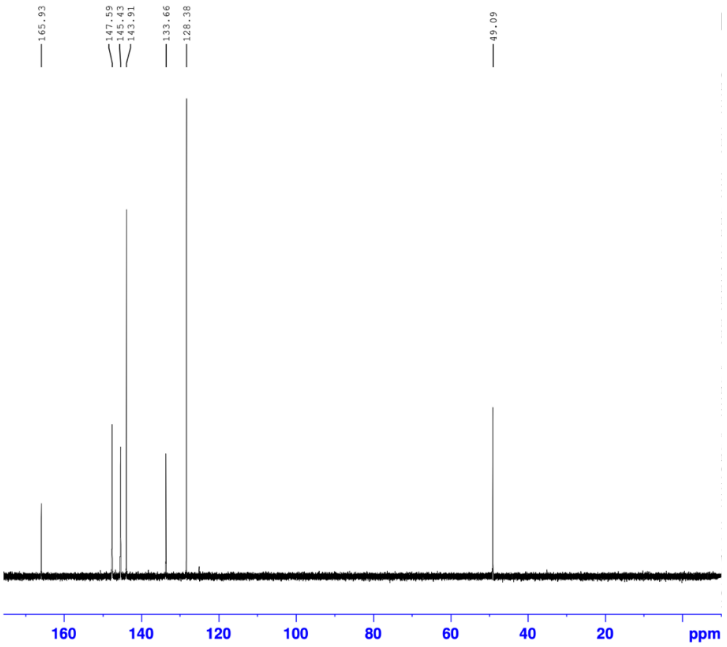


**Supplementary Fig. 25. $^{13}C$ NMR of $MNA^{+}$.**

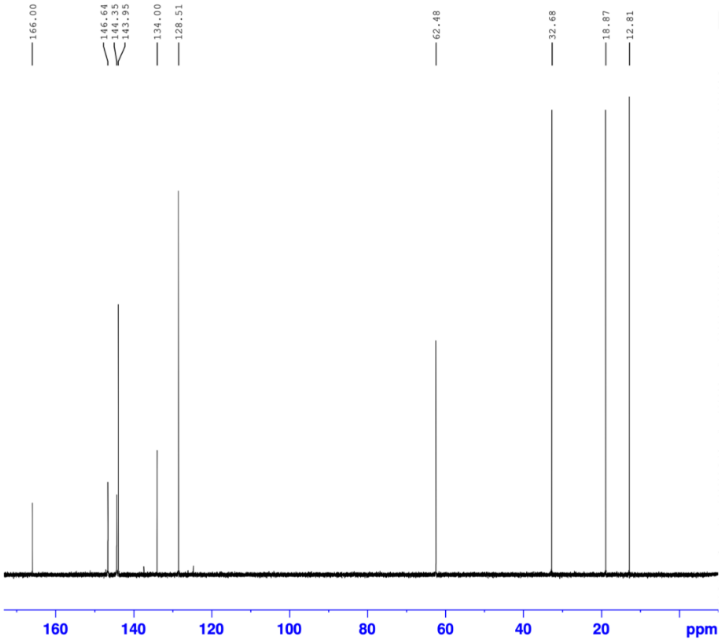


**Supplementary Fig. 26. $^{13}C$ NMR of $BuNA^+$.**

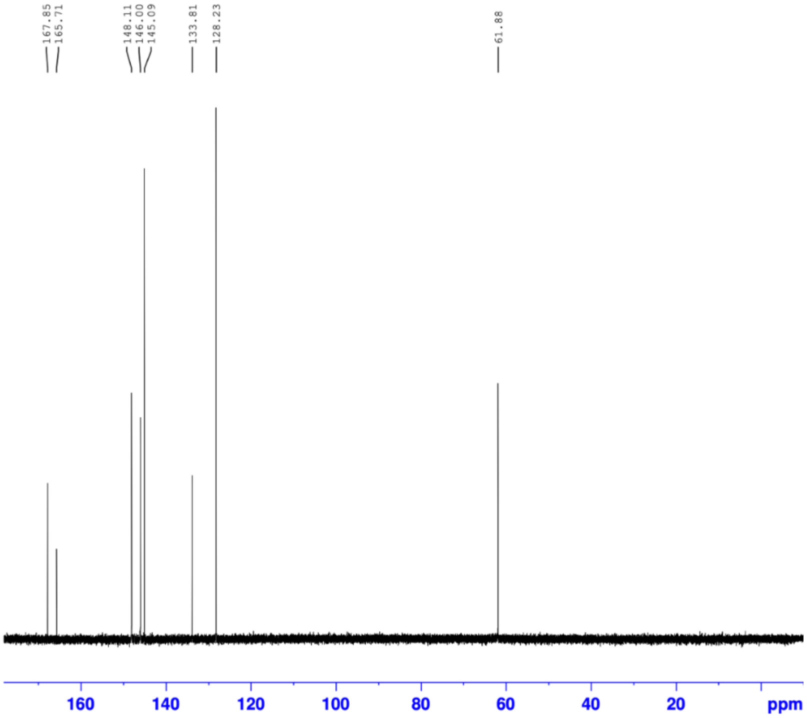


**Supplementary Fig. 27. $^{13}C$ NMR of $AmNA^{+}$.**
